# Genetically defined dopamine neuron subpopulations differentially modulate movement across timescales

**DOI:** 10.64898/2026.12.07.771975

**Authors:** Q. He, K. Quinn, R. Awatramani, D.A. Dombeck

**Affiliations:** Department of Neurobiology, Northwestern University, Evanston, IL, USA; Department of Neurology, Northwestern University, Chicago, Illinois, USA; Aligning Science Across Parkinson’s (ASAP) Collaborative Research Network, Chevy Chase, MD, USA

## Abstract

Dopamine reinforces movements over long timescales, but whether it can also modulate movement on the rapid, moment-to-moment timescale remains controversial. Previous research using dopamine neuron optogenetic activation arrived at different conclusions^1–12^, some finding more canonical slower reinforcement-like effects^3,4,13^ and others finding the controversial rapid modulation of movements^1,2,8^. Aberrant over-stimulation or incorrectly timed stimulation is often used to explain the rapid effects as non-physiological^3,5,14^, but an emerging, alternative explanation posits that dopamine neurons exist as a heterogeneous population with different subpopulations defined by unique functions, projections and molecular expression patterns^15–18^. However, the causal effects of rapid manipulation of different dopamine genetic subpopulations on movement is currently unknown. Here, we show that physiologically calibrated optogenetic stimulation of Anxa1+ or Calb1+ substantia nigra pars compacta (SNc) neurons, two key genetically defined subpopulations of dopamine neurons, at movement onset have unique effects on self-initiated movement, each largely aligning with the different previous research results. Anxa1+ subpopulation activation at onsets rapidly biased animals towards locomotion by increasing locomotion probability, consistent with the previous rapid effects^1,2^, whereas Calb1+ subpopulation activation did not rapidly bias animals towards locomotion and instead shortened the time to the next onset, consistent with action reinforcement-like effects^3,4,10^. Our findings reconcile previously conflicting results and now definitively establish (Anxa1+) dopamine neurons as a moment-to-moment modulator of movement. More broadly, our results indicate that dopamine genetic subpopulations engage distinct basal ganglia circuits to influence different aspects of motor behavior—a framework that may inform the understanding of motor symptoms in Parkinson’s disease.

## Introduction

Animals readily learn to repeat actions that lead to positive outcomes, and dopamine has long been implicated as a key neuromodulator underlying such operant reinforcement^19–22^. Mice, for example, learn to repeat an action to obtain direct stimulation of dopamine neurons^13,23,24^ or intracranial infusion of dopaminergic stimulants^25^. Brief optogenetic stimulation of dopamine neurons paired with sensory cues^6,26,27^ or specific spontaneous action segments^3,4^ promotes future usage of the associated movements, imparting an action-selection bias-like effect. Though the exact nature of the reinforcement signal, the learning rules underlying it, and its precise timescale of influence^10,28,29^ are active areas of research^30^, it is generally accepted that dopamine shapes future movement usage through bidirectional modulation over long timescales (many seconds to days) — effects we group together here and refer to as slow “reinforcement-like” effects.

In contrast, other studies have found much more rapid (sub-second) effects of dopamine activation on movement that is inconsistent with the timescale of reinforcement-like effects. Optogenetic activation of dopamine neurons in the SNc or their axons in the dorsal striatum increased the probability of locomotion initiation within hundreds of milliseconds during unrewarded, self-initiated locomotion^1,2^. Further, in a rewarded task, SNc dopamine neuron activation rapidly altered dexterous movement kinematics^8^. These rapid effects could be mediated by fast modulation of striatal neuron excitability^31^, yet whether they reflect a physiological function of dopamine dissociable from action reinforcement-like effects remains controversial. For example, some studies argue that these rapid effects stem from eliciting supra-physiological dopamine levels^3,5,14^, while other studies have found that genetic disruption of phasic dopamine release leaves movement largely intact^32^ and neither optogenetic activation nor inhibition of dopamine neurons altered peak velocity of self-paced forelimb movements^9^. Thus, whether dopamine can modulate movement on the rapid, moment-to-moment timescale remains highly controversial.

Here we asked whether an emerging framework, which is establishing dopamine neuron subtypes defined by unique functions, projections and molecular expression patterns, might help resolve these discrepancies. Transcriptomic studies identified multiple SNc dopamine subtypes based on their molecular expression profiles and found that the axons of many of these subtypes target different striatal sub-regions and their somas sit in different regions of the SNc^15,33–37^. To access these subtypes, recent research has used marker genes enriched in particular subtypes to drive recombinase expression, labeling subpopulations that each span one or more of these transcriptomic subtypes^16^. Recordings from several of these different dopamine subpopulations in behaving mice revealed that they have different functions^16,36,38^. For example, the Anxa1+ dopamine neurons of the ventral SNc have axons targeting dorsal and dorsal lateral striatum (DLS) and signal during movement accelerations but not during unexpected rewards, while the Calb1+ dopamine neurons of the dorsal SNc target more medial striatum (MS) and signal during decelerations and robustly respond to unexpected reward^16,37^ (anatomical schematics in **Fig. 1a**; accessed populations previously termed subtypes^16^, referred to here as subpopulations). Thus, these genetically accessed subpopulations may be embedded in different circuits and exert unique influence on behavior. Interest in these specific genetic subpopulations is growing because Anxa1+ and Calb1+ dopamine neurons were recently found to be selectively vulnerable and resilient, respectively, in animal models of Parkinson’s Disease (PD) and in human postmortem brain tissue^17,18,39^. Importantly, since the functional and anatomical properties of these subpopulations of dopamine neurons were only recently discovered, differences in reporter expression and/or stimulation fiber placement in the midbrain and striatum across the earlier studies could explain their contrasting results, particularly with respect to rapid modulation of movement. Several recent studies have begun to address the causal roles of these genetic subpopulations in movement^17,18,40–42^, but these studies relied on chronic ablation or slow chemogenetic inhibition, leaving the effects of rapid, dopamine subpopulation-specific activation on movement unknown.

**Figure 1:**
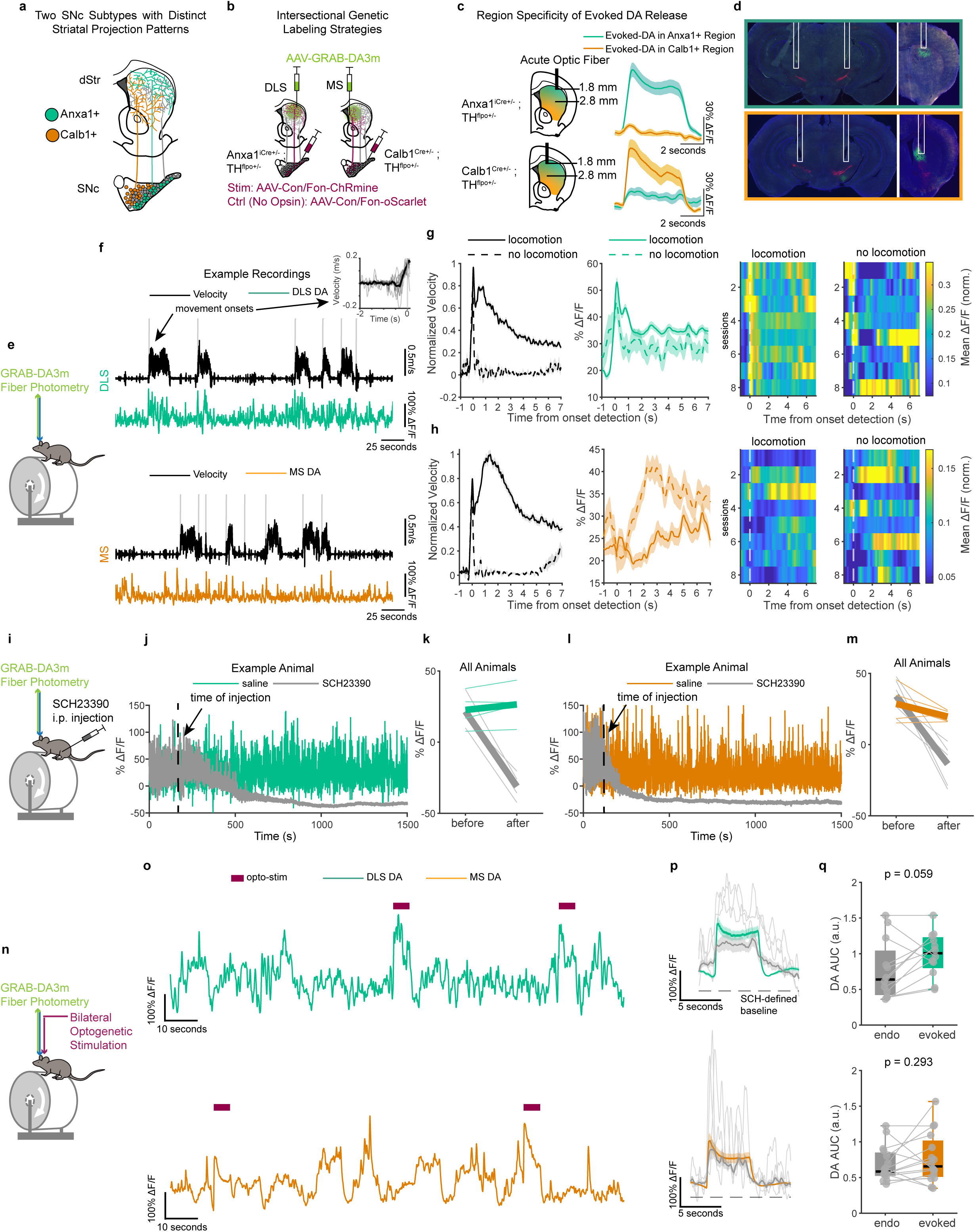
Calibrated subtype-specific stimulation evokes region-selective dopamine increases highly similar to the largest endogenous transients in each striatal region. **a.** Schematic of the two SNc dopamine subtypes and their striatal projection patterns. Anxa1+ (teal) projects to DLS; Calb1+ (orange) projects to MS; other dopamine subtypes shown in grey. **b.** Intersectional genetic strategy. Anxa1-iCre or Calb1-Cre mice were crossed to TH-Flpo and received SNc injection of AAV-Con/Fon-ChRmine (stimulation groups) or AAV-Con/Fon-oScarlet (control groups), together with injection of AAV-GRAB-DA3m into DLS or MS. **c.** Acute fiber photometry of region-specific evoked dopamine release, recorded at 1.8 and 2.8 mm below dura in the acute-calibration group (n = 4 Anxa1+ and 4 Calb1+ mice). Traces, evoked dopamine (from SNc CHRmine soma stimulation) in the Anxa1+ (teal) and Calb1+ (orange) regions for Anxa1 (top) and Calb1 (bottom) mice. Shaded regions denote trial mean ± s.e.m. **d.** Representative histology showing chronic fiber placements and ChRmine or oScarlet expression in SNc (left) and GRAB-DA3m expression and fiber placement in striatum (right), for Anxa1 (top) and Calb1 (bottom) mice. White outlines, fiber tracts. **e.** Schematic of head-fixed mouse on cylindrical treadmill with GRAB-DA3m fiber for striatum photometry. **f.** Example recordings of treadmill velocity (black) with simultaneous dopamine ΔF/F from GRAB-DA3m fiber photometry in DLS (top) or MS (bottom). Vertical grey lines, detected movement onsets. Scale bars, 0.5 m s⁻¹, 100% ΔF/F and 25 s. Inset on the top right, velocity aligned to detected onsets for an example session. Grey, individual onsets; black, mean. **g.** Anxa1+ region (DLS). Left, normalized velocity aligned to onset detection (at 0sec) for onsets followed by locomotion (solid) or no locomotion (dashed). Middle, corresponding GRAB-DA3m ΔF/F. Shaded regions denote trial mean ± s.e.m. Right, mean normalized ΔF/F for each session, for locomotion (left) and no-locomotion (right) onsets. n = 8 sessions from 4 mice. **h.** Same as g. for the Calb1+ region (MS). n = 8 sessions from 4 mice. **i.** Schematic of systemic SCH23390 administration during GRAB-DA3m photometry to define the no-dopamine-bound baseline. **j.** Example DLS GRAB-DA3m photometry recording following saline (teal) or SCH23390 (grey) injection. Dashed line, time of injection. **k.** Mean DLS ΔF/F before and after SCH23390 injection for all mice. Thin lines, individual mice; thick lines, group mean. Fluorescence decreased by 52.71 ± 5.56% ΔF/F (mean ± s.e.m.) after SCH23390; n = 5 mice. **l,m.** Same as j.,k. for MS. m. Fluorescence decreased by 47.82 ± 8.27% ΔF/F (mean ± s.e.m.); n = 5 mice. **n.** Schematic of bilateral SNc optogenetic stimulation with simultaneous striatal GRAB-DA3m fiber photometry. **o.** Example GRAB-DA3m photometry traces from DLS (top, teal) and MS (bottom, orange). Magenta bars, 5 s stimulation epochs (635 nm, 6 Hz trains of 125 Hz pulses; Optical powers at fiber tip, 0.1 mW for Anxa1+ and 1 mW for Calb1+). **p.** Stimulation-evoked GRAB-DA3m fluorescence in DLS (top) and MS (bottom). Thin grey lines, examples of large endogenous transients; thick grey lines, mean of large endogenous transients; thick colored lines, mean of the median evoked transient per session. Shaded regions denote mean ± s.e.m. Dashed line, SCH23390-defined baseline. **q.** Integrated GRAB-DA3m fluorescence (AUC, referenced to the SCH23390-defined baseline) for the largest endogenous 5 s transient per session versus the stimulation-evoked mean transient, in DLS (top) and MS (bottom). Dots, individual sessions; lines connect sessions. DLS, P = 0.0590; MS, P = 0.2930, two-sided Wilcoxon signed-rank test. DLS, n = 14 sessions from 7 mice; MS, n = 16 sessions from 9 mice. Box plots show the median (centre line) and the interquartile range (IQR; box bounds, 25th–75th percentiles); whiskers extend to the minimum and maximum values, truncated at 1.5 × IQR from the box edges. Optical powers at fiber tip, 0.1 mW for Anxa1+ and 1 mW for Calb1+ (Methods).

## Results

Anxa1 and Calb1 expression define distinct populations in dopamine neuron transcriptomic space, and spatial transcriptomics depicts these populations in the ventral and dorsal SNc respectively^43^. To test the rapid, causal roles of Anxa1+ and Calb1+ dopamine neurons in movement, we gained access to these genetic subpopulations using intersectional genetics by crossing Anxa1-iCre or Calb1-Cre mouse lines with a TH-Flpo line to generate two groups for each subpopulation: a stimulation group expressing the optogenetic actuator ChRmine in the SNc (Anxa1-stimulation group, N=7 mice; Calb1-stimulation group, N=9 mice; SNc viral injection of AAV-Con/Fon-ChRmine) and a control group expressing the non-functional fluorophore oScarlet instead of ChRmine^44^ (Anxa1-control group, N=5 mice; Calb1-control group, N=5 mice; SNc viral injection of AAV-Con/Fon -oScarlet) (Fig. 1b, d). We chronically implanted optical fibers bilaterally into the SNc for stimulation of Anxa1+ or Calb1+ somata and expressed GRAB-DA3m^45^ in DLS or MS and used fiber photometry to record dopamine ΔF/F transients (referred to here as dopamine signaling or release) in all groups (**Fig. 1b,d**). To confirm the regional specificity of stimulation-evoked dopamine release (Anxa1+ projecting to DLS and Calb1+ to MS)^16^, we used acute fiber photometry across different striatal depths in a separate (fifth) group of mice (acute-calibration group, n=4 Anxa1+ and n=4 Calb1+), verifying that evoked dopamine signaling was largely restricted to each subpopulation’s projection region (**Fig. 1c**). We therefore implanted our chronic photometry fibers in DLS or MS in all stimulation and control groups and used regional dopamine transients as a proxy for Anxa1+ and Calb1+ dopamine release, respectively.

We first sought to establish the endogenous dopamine signaling occurring during spontaneous locomotion in the Anxa1+ and Calb1+ striatal target regions so that we could use this information to calibrate our optogenetic stimulation. We habituated mice in all groups to a head-fixed cylindrical treadmill paradigm (without external cues or rewards) until they routinely and spontaneously transitioned between rest and locomotion bouts and, in the control group, we recorded dopamine signaling (**Fig. 1e, f**). We found that Anxa1+ and Calb1+ projection regions displayed distinct dopamine signaling patterns starting at the short postural adjustments that preceded locomotion bouts, which we term “onsets” (or “movement onsets”) (**Fig. 1f-h**). Though the initial moments of these onsets were highly stereotyped, some transitioned into locomotion bouts (locomotion onsets; see Methods) while the others did not lead to locomotion and instead the mice returned to a resting state (no-locomotion onsets) (**Fig. 1g,h**). In the Anxa1+ region, dopamine increased and was sustained over multiple seconds (>5 s) at locomotion onsets, but was brief and transient at no-locomotion onsets (**Fig. 1g**). In contrast, in the Calb1+ region, dopamine increased and was sustained at no-locomotion onsets, with only a small-amplitude sustained increase at locomotion onsets (**Fig. 1h**).

Interpreting the magnitude of dopamine signaling also required us to establish the baseline (no dopamine bound) fluorescence level, which we accomplished through administration of the D1R antagonist SCH23390 systemically for our D1R-derived GRAB-DA3m sensor to our control group mice^9,45^ (**Fig. 1i**). This led to a decrease in GRAB-DA3m fluorescence by 52.71 ± 5.56% ΔF/F (mean ± s.e.m., n = 5 mice) and 47.82 ± 8.27% ΔF/F (mean ± s.e.m., n = 5 mice) in the Anxa1+ and Calb1+ regions, respectively (**Fig. 1j-m**), indicating that GRAB-DA3m signals reflect phasic fluctuations on top of a tonic dopamine level. We used these antagonist-defined baselines as reference points for subsequent calibration. Taken together, both Anxa1+ and Calb1+ projection regions often displayed multi-second (often >5 s) sustained dopamine increases, on top of a tonic dopamine level, starting at movement onsets, with the Anxa1+ and Calb1+ increases associated with locomotion onsets and no-locomotion onsets, respectively. We next sought to mimic these signaling patterns using optogenetic stimulation to determine their effects on movement.

Some optogenetic stimulation studies reporting slower reinforcement-like effects of dopamine have argued that the rapid modulation of movement observed in other optogenetic studies may reflect aberrant over-stimulation^3,5,14^. At the same time, dopamine’s (rapid) effects on movement could be subtle, providing small moment-by-moment biases towards or away from movement initiation. We therefore reasoned that our evoked dopamine signaling should be within the endogenous range, to address concerns of over-stimulation, but at the highest end of this range, to provide the best chance of observing and quantifying its effects. Since onset-associated increases in dopamine signaling were often sustained for >5 s (**Fig. 1f-h**), we sought to evoke increases of similar duration in our Anxa1-stimulation and Calb1-stimulation groups.

We accomplished this by providing 5 s of optical stimulation (635 nm red light) delivered in 6 Hz trains of 125 Hz pulses (to avoid constant illumination), as done previously^1^. To determine the optical power, we calculated the integrated dopamine signaling in 5 s sliding windows across each recording session from each mouse (referenced to the antagonist-defined baseline) and identified the window with the largest 5 s integral per session as the upper bound of the endogenous range. We then adjusted the optical power to match this value as closely as possible (0.1 mW for Anxa1+; 1 mW for Calb1+; mean Anxa1+ endogenous largest integral: 0.77±0.12 vs. evoked: 0.99±0.089, signed-rank p=0.059; mean Calb1+ endogenous largest integral: 0.68±0.061 vs. evoked: 0.77±0.086, signed-rank p=0.293; **Fig. 1n-q**). While the ratio of the average evoked to the largest endogenous dopamine transient integral was close to unity across all sessions (**Fig. 1p**), ongoing endogenous signaling generated variations in this ratio across individual stimulations, sessions and mice (**Fig. 1q**; **Supp. Fig. 4**)—variability that we later take advantage of (below) to demonstrate the robustness of our results across different levels of evoked dopamine. Finally, since ChRmine is highly sensitive and can be activated by shorter-wavelength light, we also confirmed that the blue light used for striatal photometry recordings did not evoke ChRmine-mediated dopamine release (**Supp. Fig. 1**).

Overall, this provided us with calibrated, subpopulation-specific optogenetic stimulation parameters able to evoke region-selective dopamine increases with highly similar magnitudes to the largest endogenous transients observed in each striatal region. We next used this capability to investigate the causal roles different genetic subpopulations play in the transition to locomotion from movement onsets.

Several recent closed-loop studies have demonstrated that the behavioral state at the moment of dopamine neuron stimulation can shape the subsequent effect on movement^2–4,8^. Since here we observed rapidly changing, distinct dopamine signaling in the Anxa1+ and Calb1+ striatal target regions at locomotion versus no-locomotion onsets in our control groups (**Fig. 1g,h**), we reasoned that triggering our stimulation at these moments would provide a reasonable opportunity to observe rapid and potentially subpopulation-specific effects.

We also confirmed that the Anxa1-stimulation and Calb1-stimulation groups exhibited the same pattern of onsets and locomotion bouts as the control groups described above (**Fig. 2b,c** vs **Fig. 1f,g,h**). We therefore developed an online detection system to trigger light stimulation during the early moments of these onsets in our stimulation groups and, as a comparison, in our control groups (**Fig. 2a**). A random 65% of detected onsets (stim-trials) received the 635nm calibrated light stimulation (powers calibrated for Anxa1-stimulation and Calb1-stimulation groups separately as in **Fig. 1q**) and the remaining 35% were left unstimulated (catch-trials; **Fig. 2a, d**).

**Figure 2:**
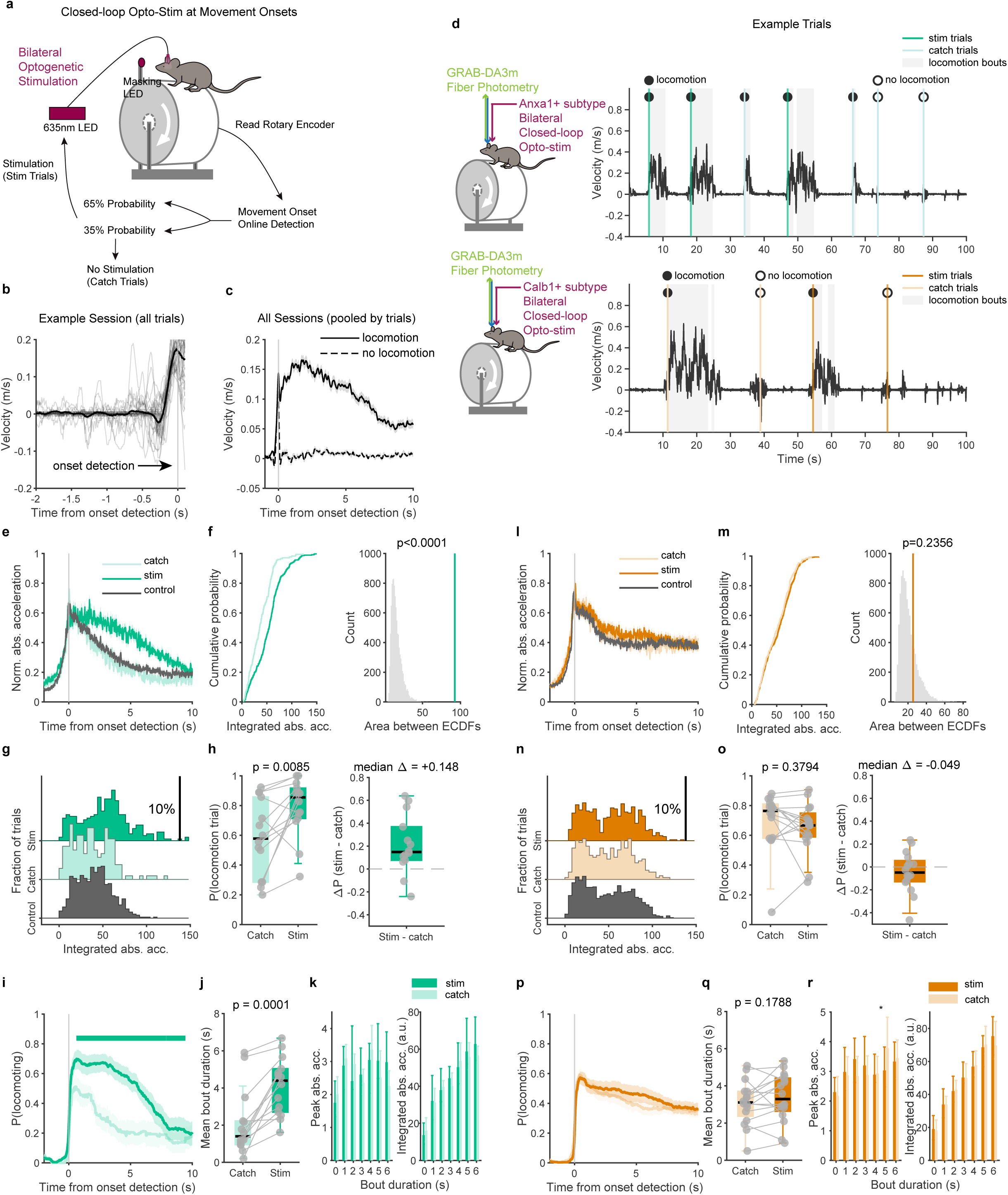
Closed-loop Anxa1+, but not Calb1+, neuron activation following movement onsets rapidly and continuously biased animals towards locomotion bouts by increasing locomotion probability. **a.** Schematic of the closed-loop optogenetic stimulation paradigm. Movement onsets were detected online from the rotary encoder; each detected onset triggered either bilateral 635 nm optogenetic stimulation with 65% probability (stim trials) or no stimulation with 35% probability (catch trials). **b.** Treadmill velocity aligned to online onset detection (vertical line) for all trials in an example session. Grey, individual onsets; black, mean velocity. **c.** Treadmill velocity aligned to onset detection (at 0 sec) for all trials pooled across sessions, separated into onsets followed by locomotion (solid) or no locomotion (dashed). Shaded regions denote mean ± s.e.m. **d.** Example velocity traces from an Anxa1-stimulation session (top) and a Calb1-stimulation session (bottom). Black trace, treadmill velocity; vertical lines, start of stim trials (dark) and catch trials (light); grey shading, locomotion bouts; ●, onsets followed by locomotion (locomotion onsets); ○, onsets followed by no locomotion (no-locomotion onsets). **e–k.** Anxa1-stimulation and Anxa1-control groups (n = 7 mice, 14 sessions, 370 stim trials, 175 catch trials, 633 control trials). **e.** Triggered average of normalized absolute acceleration aligned to onset detection for stim (dark teal), catch (light teal) and Anxa1-control (grey) trials. Shaded regions denote trial-pooled mean ± s.e.m. **f.** Left, empirical cumulative distribution functions (ECDFs) of integrated absolute acceleration (over the first 5 s after onset) for stim (dark) and catch (light) trials. Right, null distribution of the area between ECDFs (grey) and observed value (vertical line); P < 0.0001, shuffle test with 10,000 shuffles. **g.** Distributions of integrated absolute acceleration for stim, catch and control trials. **h.** Left, probability that an onset transitions into a locomotion bout in catch and stim trials; 12 out of 14 sessions showed increased probability; P = 0.0085, two-sided Wilcoxon signed-rank test. Right, change in transition probability in stim relative to catch trials; median increase, 0.148. Box plots show the median (centre line) and the interquartile range (IQR; box bounds, 25th–75th percentiles); whiskers extend to the minimum and maximum values, truncated at 1.5 × IQR from the box edges. Dots, individual sessions; lines connect sessions. **i.** Probability of locomotion over time, aligned to onset detection, for stim and catch trials. Horizontal bar, time bins in which stim exceeds catch; cluster-based permutation test with 5,000 permutations, cluster-forming threshold P < 0.05, significant cluster onset at 620ms. Shaded regions denote mean ± s.e.m. **j.** Mean locomotion bout duration per session in catch and stim trials; P = 0.0001, two-sided Wilcoxon signed-rank test. Box plots as in **h**. **k.** Peak (left) and integrated (right) absolute acceleration within locomotion bouts, binned by bout duration. No bin differed significantly between stim and catch trials (all P > 0.05, two-sided Wilcoxon rank sum test; P values reported in stats table). Error bars, mean ± s.e.m. **l–r.** Same as **e–k**, but for the Calb1-stimulation and Calb1-control groups (n = 9 mice, 16 sessions, 632 stim trials, 352 catch trials, 1,117 control trials). **m.** P = 0.2356, shuffle test with 10,000 shuffles. **o.** P = 0.3794, two-sided Wilcoxon signed-rank test; median change in probability, −0.049. **p.** No significant clusters, cluster-based permutation test with 5,000 permutations, cluster-forming threshold P < 0.05. **q.** P = 0.1788, two-sided Wilcoxon signed-rank test. **r.** One bin remained significant after Bonferroni correction for seven comparisons (peak abs. acceleration in locomotion bouts 5-6s, P = 0.0022, two-sided Wilcoxon rank sum test, other non-significant P values reported in stats table).

As a gross measure of the effect of stimulation on movement, we first plotted the average absolute acceleration triggered on onsets for stim- vs catch-trials across all mice in each group. We found a significant increase in absolute acceleration in the Anxa1-stimulation group in stim-trials (n =370 stim-trials) compared to both catch-trials (n = 175 catch trials, shuffle test, see Methods, with 10,000 shuffles, p<0.0001) and all trials (stim and catch) from the Anxa1-control group (**Fig. 2e,f,g**; n = 633 control trials, shuffle test with 10,000 shuffles, p<0.0001). Surprisingly, no detectable difference in absolute acceleration was observed in the Calb1-stimulation group in stim-trials compared to either catch trials or all trials from the Calb1-control group (**Fig. 2l,m,n**; n = 632 stim-trials, 352 catch trials, and 1117 control trials, shuffle test with 10,000 shuffles, p = 0.2356).

The increase in absolute acceleration in the Anxa1-stimulation group could be caused by an increase in the probability that each onset transitions to locomotion (increase in locomotion vs no-locomotion onsets), an increase in acceleration magnitude during each locomotion bout, or both. Interestingly, we found an increase in locomotion probability from movement onsets in the Anxa1-stimulation group in stim-trials compared to catch trials, robust across a wide range of locomotion classification criteria (**Fig, 2h**; **Supp. Fig. 2**; n=14 sessions, signed-rank p=0.0085, 12 out of 14 sessions with increased probability, median increase 0.148). This stimulation produced a continuous bias towards locomotion that reached significance within the first second of stimulation (**Fig. 2i**; 620 ms, cluster-based permutation test, 5000 permutations, cluster-forming threshold p < 0.05), and led to an increase in mean locomotion bout duration (**Fig. 2j**, **Supp. Fig. 3a**; n=14 sessions, signed-rank p=0.0001). This effect was also present from the earliest trials of each session; when we divided sessions into quartiles based on normalized session time, Anxa1+ stimulation significantly increased locomotion probability within each quartile (**Supp. Fig. 3b**, two-sided Fisher’s exact test, with Benjamini–Hochberg correction across quartiles, p (Q1) = 0.0012, p(Q2) = 0.012, p(Q3)= 0.026, p(Q4) =0.025), indicating that the increased locomotion probability is immediate rather than emerging gradually over repeated stimulations. However, we did not find evidence of an increase in acceleration magnitude during locomotion bouts in the Anxa1-stimulation group in stim-trials compared to catch trials (**Fig. 2k, Supp. Fig. 3e**, all comparison p-values> 0.05, rank sum with Bonferroni correction). We also did not find evidence of an increase in either locomotion probability, locomotion bout duration, or acceleration magnitude during locomotion bouts in the Calb1-stimulation group in stim-trials compared to catch trials (**Fig. 2l-r, Supp. Fig. 3c,d, f**; n=16 sessions, signed-rank for locomotion probability p=0.3794, median probability decrease 0.049, signed-rank for mean bout duration p=0.1788). Thus, during self-initiated treadmill locomotion, closed-loop Anxa1+ neuron activation following movement onsets rapidly and continuously biased animals towards locomotion bouts by increasing locomotion probability. In contrast, comparable Calb1+ activation did not change the probability that movement onsets transitioned into locomotion bouts, nor did it modulate characteristics of locomotion such as acceleration.

Importantly, as noted above, we observed variations in the ratio of evoked to (the largest) endogenous dopamine transient integrals across individual stimulations and sessions. This gave us the ability to determine whether the rapid increase in locomotion probability we found from Anxa1+ neuron stimulation depended on the amount of evoked dopamine release and if our effect was only observed for the largest (“over-stimulation”) evoked transients. However, when we divided the trials into quartiles based on evoked transient size, we found that the increase in locomotion probability was actually most robust for the smallest transient groups and was largely abolished for the largest transient group (**Supp. Fig. 4a-d**, n = 14 sessions, Wilcoxon signed-rank test with Bonferroni correction, p (Q1) = 0.0063, p(Q2) = 0.0049, p(Q3) = 0.1514, p(Q4) = 0.7197, asterisks denote p<0.0125 (p<0.05/4 comparisons)). For an even more conservative selection of evoked transients against over-stimulation, we further sub-selected only the trials in which the evoked transients were smaller than the largest endogenous transient recorded in their respective sessions. Even under this stringent criterion, the increase in locomotion probability from Anxa1+ stimulation remained robust (**Supp. Fig. 4 e-f**, n = 6 sessions, Wilcoxon signed-rank test p = 0.0312, 6 out of 6 sessions showed an increase in locomotion probability).

Since Anxa1+, but not Calb1+, stimulation rapidly increased locomotion probability from onsets, we next asked whether Calb1+ neuron stimulation might instead modulate movement on a different timescale not revealed by our analysis so far. Indeed, prior research found that Calb1+ dopamine neurons respond to unexpected rewards and their responses scaled with the reward size^16^, a signature of the reward prediction error signal that has previously been linked to reinforcement learning^46^. We therefore reasoned that Calb1+ dopamine neurons might exert an action reinforcement-like effect and therefore have influence over longer timescales than Anxa1+. If Calb1+ stimulation at movement onset acts as an action reinforcement-like signal, such onsets might be expected to repeat sooner^3^, reducing the inter-bout interval (IBI).

To investigate this possibility, we measured the IBI, defined as the time from movement offset of the current bout to the next detected onset (**Fig. 3a**), across our groups between stimulation and catch trials. We found a significant reduction in IBI in the Calb1-stimulation group in stim-trials compared to catch-trials, robust across inclusion criteria (see Methods) (**Fig. 3b,d; Supp. Fig. 5**; n=15 sessions, median IBI signed-rank p=0.001, percentage change signed-rank p = 0.002, empirical cumulative distribution function (ECDF) stim vs catch shuffle test p = 0.0021). No such reduction was observed in the Calb1-control group between stim-trials and catch-trials (**Fig. 3c**; n = 19 sessions, median IBI signed-rank p = 0.952, percentage change signed-rank p = 1.000). Surprisingly, no detectable difference in IBI was observed in the Anxa1-stimulation group in stim-trials compared to catch trials (**Fig. 3e,g**; stimulation group n=12 sessions, median IBI signed-rank p=0.176, percentage change signed-rank p = 0.110, ECDF stim vs catch shuffle test p = 0.207) or in the Anxa-control group (**Fig. 3f**; n = 19 sessions, median IBI signed-rank p = 0.748, percentage change signed-rank p = 0.110). To determine when the difference in IBI emerged, we computed, for each session, the cumulative fraction of trials in which the next onset had occurred (next trial had begun), as a function of time from the start of the IBIs (**Fig. 3h,i**). Averaged across all sessions, in the Calb1-stim group, this fraction rose faster after stim-trials than after catch-trials with a significant difference starting at ∼5 s and lasting to about 25 s after the start of the IBI (**Fig. 3h**, cluster-based permutation test, n = 15 sessions, p (5.94 to 26.38s)= 0.0018; a weak cumulative effect over the session was also observed for locomotion probability, see **Supp. Fig. 6**). In contrast, we did not find a significant difference between stim- and catch-trials in the Anxa1-stim group (**Fig. 3i**, cluster-based permutation test, n = 12 sessions, no significant clusters).

**Figure 3:**
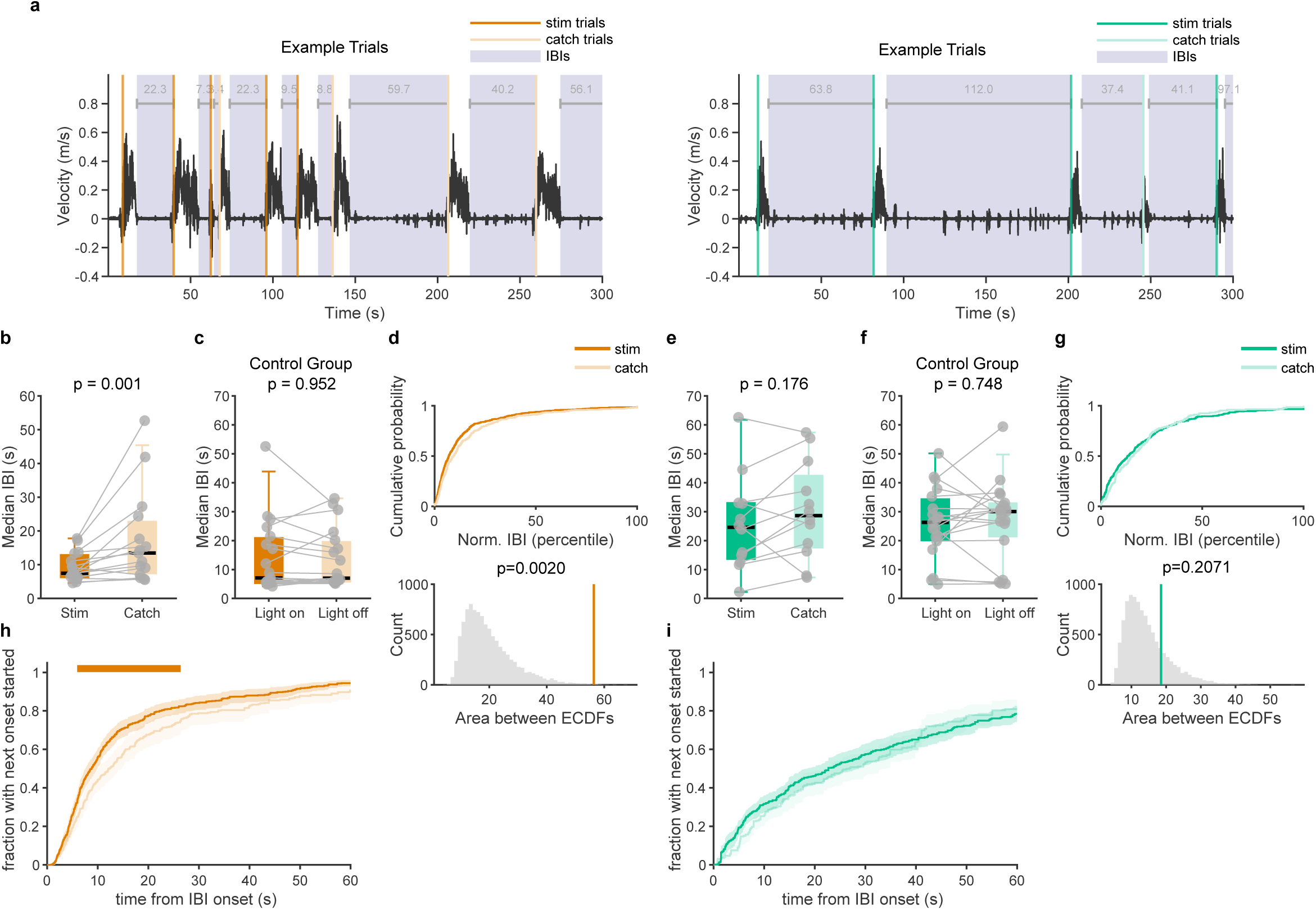
Closed-loop activation of Calb1+, but not Anxa1+, dopamine neurons at movement onset decreases the time to future action through a reinforcement-like effect. **a.** Example velocity traces from a Calb1-stimulation mouse (left) and an Anxa1-stimulation mouse (right). Vertical lines, stim trials (dark) and catch trials (light); shading and brackets, inter-bout intervals (IBIs), defined as the time from the offset of a bout to the next detected onset, with durations in seconds. **b–d.** Calb1-stimulation and Calb1-control groups (Sessions with median catch IBI outside 5–60 s excluded, see Methods, n = 15 sessions from 9 stimulation mice, 19 sessions from 5 control mice). **b.** Median IBI for stim and catch trials; P = 0.0010, two-sided Wilcoxon signed-rank test. Dots, individual sessions; lines connect sessions. **c.** Calb1-control group. Median IBI for light-on and light-off trials; P = 0.9520, two-sided Wilcoxon signed-rank test. **d.** Left, ECDFs of normalized IBI (percentile-normalized within each session) for stim and catch trials. Right, null distribution of the area between ECDFs from 10,000 shuffles (grey) and observed value (vertical line); P = 0.0021, shuffle test. **e–g.** Same as **b–d**, but for the Anxa1-stimulation and Anxa1-control groups (n = 12 sessions from 7 stimulation mice, 19 sessions from 5 control mice). **e.** P = 0.1760. **f.** P = 0.7480. **g.** P = 0.2070, shuffle test. **h.** The cumulative fraction of trials in which the next onset had occurred (next trial had begun) as a function of time from the start of the current IBI, for stim (orange) and catch (light orange) trials. Lines, mean across sessions; shaded regions, ± SEM (n = 15 sessions from 9 mice). The bar at top marks the significant cluster (paired cluster-based permutation test with 5000 permutations, cluster-forming threshold P < 0.05, significant cluster from 5.94 to 26.38 s, p = 0.0018). **i.** Same as h, but for the Anxa1-stimulation group (n = 12 sessions from 7 mice, no significant clusters).

We next asked whether our Calb1+ stimulation effect depended on the magnitude of evoked dopamine release compared to the largest endogenous transients, as we did above for Anxa1+ stimulation (**Supp. Fig. 4**). When we divided the trials into quartiles based on Calb1+ evoked transient size, we found that the decrease in IBI was most robust for the smallest transient groups and was largely abolished for the largest transient group (**Supp. Fig. 4g-j**, n = 15 sessions, Wilcoxon signed-rank test with Bonferroni correction, p (Q1) = 0.0084, p(Q2) = 0.0084, p(Q3) = 0.002, p(Q4) = 0.978, asterisks denote p<0.0125 (Bonferroni correction for 4 comparisons)). When we further sub-selected to include only the trials in which the Calb1+ evoked transients were smaller than the largest endogenous transient recorded in their respective sessions, the decrease in IBI from Calb1+ stimulation remained robust (**Supp. Fig. 4k,l**, n = 15 sessions Wilcoxon signed-rank test p = 0.001).

Together with the results in Figure 2, these findings demonstrate unique causal influences of Anxa1+ vs Calb1+ dopamine subpopulation stimulation on self-initiated locomotion, with Anxa1+ stimulation rapidly increasing moment-to-moment locomotion probability and Calb1+ stimulation decreasing the time to future action through a reinforcement-like effect.

Thus far, our (closed-loop stimulation) experiments have established that Anxa1+ stimulation at movement onset rapidly increases locomotion probability (**Fig. 2**), while Calb1+ stimulation produces an action reinforcement-like effect by reducing the IBI (**Fig. 3**). Interestingly, some of the previous dopamine neuron optogenetic stimulation studies finding movement effects were performed in an open-loop configuration, where the stimulation was applied at random times with respect to behavior^1,2^. Though this previous research did not target specific genetic subpopulations, it prompted us to ask whether our subpopulation-specific stimulation results might be contingent on the temporal alignment with onsets. In particular, one might expect the rapid Anxa1+ effect to persist when stimulation is delivered at random times since it operates on a moment-to-moment timescale without apparent history dependence, whereas the Calb1+ effect might not persist because, without consistent association to a specific action state, there is no defined action to reinforce.

To test these predictions, we generated two additional mouse stimulation groups (Anxa1-open-stimulation group, N=8 mice; Calb1-open-stimulation group, N=7 mice) with identical viral injections, stimulating and recording fiber locations, treadmill training and optogenetic stimulation parameters to our closed-loop stimulation groups. The only difference was that the optical stimulation was no longer triggered by movement onsets. Instead, we delivered stimulations at random times throughout each 30-minute session (40-60 s ITI, **Fig. 4a**).

**Figure 4:**
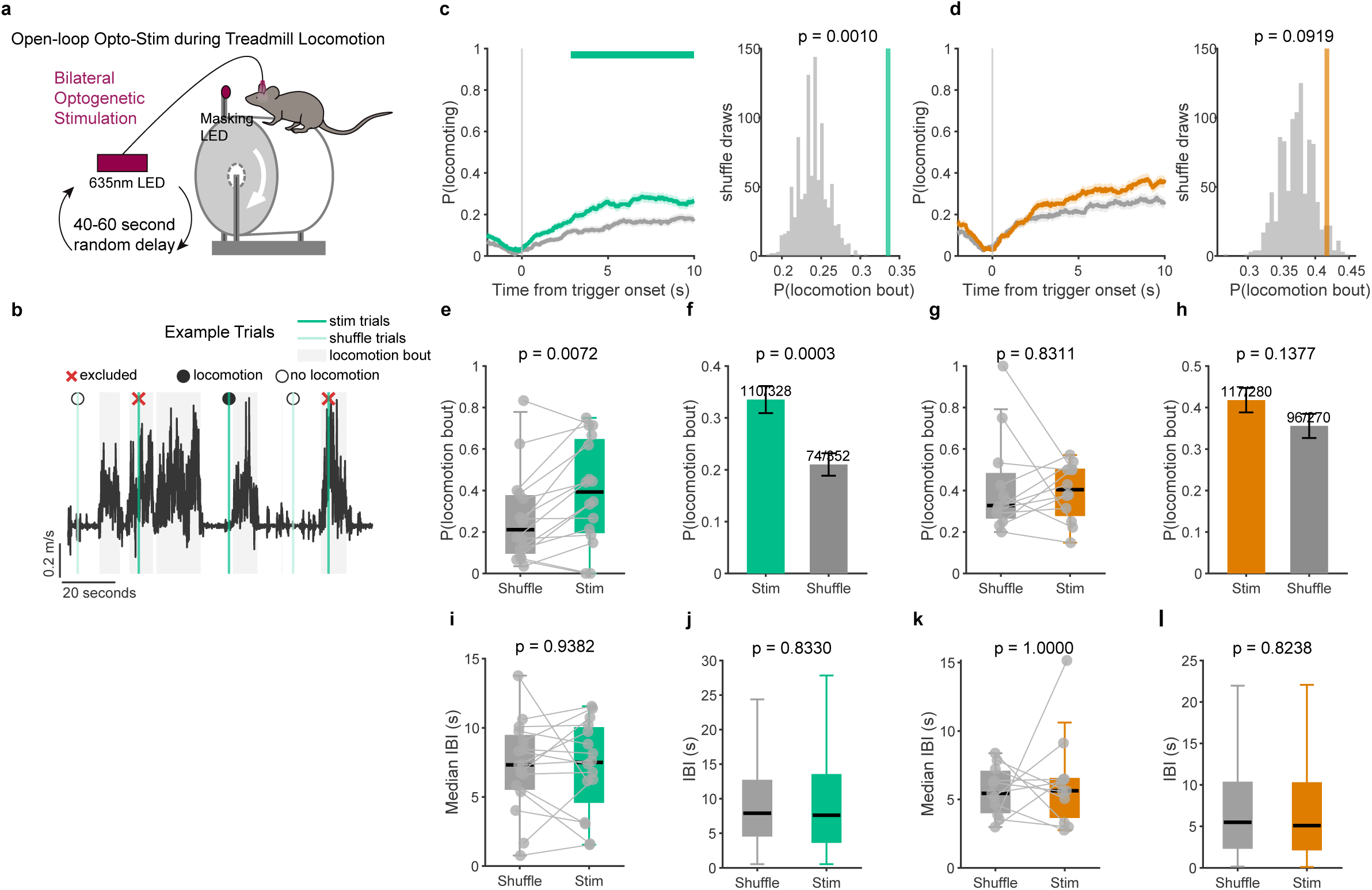
The Anxa1+ effect on locomotion probability persists even without consistent precise temporal alignment to onsets (open-loop stimulation), whereas the Calb1+ effect on inter-bout interval requires consistent precise temporal alignment to movement onset. **a.** Schematic of the open-loop paradigm. Bilateral 635 nm optogenetic stimulation was delivered at random intervals between 40–60 s, independent of behaviour. **b.** Example velocity trace from an Anxa1-open-stimulation mouse. Vertical lines, stim trials (dark) and shuffle trials (light); grey shading, locomotion bouts; ●, trials followed by locomotion; ○, trials followed by no locomotion; red crosses, trials excluded because they occurred during ongoing locomotion (triggered more than 0.5 s after bout onset). **c,e,f.** Anxa1-open-stimulation group (n = 8 mice, 16 sessions, 328 stim trials, 352 shuffle trials). **c.** Left, probability of locomotion over time aligned to trigger onset for stim (teal) and shuffle (grey) trials. Horizontal bar, time bins in which stim exceeds shuffle; cluster-based permutation test with 5,000 permutations, cluster-forming threshold P < 0.05. Shaded regions denote mean ± s.e.m. Right, null distribution of locomotion probability within the 5 s stimulation window from 1,000 shuffle draws (grey) and observed stim value (vertical line); P = 0.0010, shuffle test. **d.** Same as **c.** for the Calb1-open-stimulation group (n = 7 mice, 12 sessions, 280 stim trials, 270 shuffle trials). No significant clusters, cluster-based permutation test with 5,000 permutations, cluster-forming threshold P < 0.05; P = 0.0919, shuffle test. **e.** Probability that a trial transitions into a locomotion bout for shuffle and stim trials; 13 of 16 sessions showed increased probability; P = 0.0072, two-sided Wilcoxon signed-rank test. Box plots show the median (centre line) and the interquartile range (IQR; box bounds, 25th–75th percentiles); whiskers extend to the minimum and maximum values, truncated at 1.5 × IQR from the box edges. Dots, individual sessions; lines connect sessions. **f.** Same as **e.** with trials pooled across sessions; P = 0.0003, two-sided Fisher’s exact test. Numbers above bars, trials with locomotion/total trials; error bars, 95% confidence intervals. **g,h.** Same as **e, f.** but for the Calb1-open-stimulation group. **g.** P = 0.8311, two-sided Wilcoxon signed-rank test. **h.** P = 0.1377, two-sided Fisher’s exact test. **i.** Median IBI following shuffle and stim trials per session in the Anxa1-open-stimulation group; P = 0.9382, two-sided Wilcoxon signed-rank test. Box plots as in **e**. **j.** IBIs pooled across sessions; P = 0.8330, two-sided Wilcoxon rank-sum test. **k-l.** Same as **i–j**, but for the Calb1-open-stimulation group. **k.** P = 1.0000, two-sided Wilcoxon signed-rank test. **l.** P = 0.8238, two-sided Wilcoxon rank-sum test.

We focused our analysis on stimulation trials that (randomly) occurred outside of ongoing locomotion bouts, mostly during rest periods, but also including stimuli delivered within 0.5 s after the onset of a locomotion bout, since these closely resembled our closed-loop trials at movement onsets. As a comparison, random shuffle trials were generated by randomly selecting times from unstimulated periods using this same locomotion criteria (**Fig. 4b**). We found a significant increase in the probability of locomotion during the 5 s stimulation window in the Anxa1-open-stimulation group compared to random shuffle trials (**Fig. 4c,e,f**; shuffle test for continuous probability 1000 shuffle, p = 0.001, signed-rank for session-wise comparison p = 0.0072, 13 of 16 sessions with increased probability, Fisher’s exact for pooled trials p = 0.0003, n = 328 stim-trial and 352 shuffle-trial), an effect not seen in the Calb1-open-stimulation group (**Fig. 4d,g,h**; shuffle test for continuous probability 1000 shuffle, p = 0.0919, signed-rank for session-wise comparison p = 0.8311, Fisher’s exact for pooled trials p = 0.1377, n = 280 stim-trial and 270 shuffle-trial). Interestingly, in contrast to our closed-loop Calb1+ stimulation experiments, an effect on IBI was not observed in our Calb1-open-stimulation group (**Fig. 4k**, **l**, signed-rank for session-wise comparison p = 1, rank sum for pooled trials p = 0.8238), nor was an IBI effect seen in our Anxa1-open-stimulation group (**Fig. 4i,j**, signed-rank for session-wise comparison p = 0.9382, rank sum for pooled trials p = 0.833). Thus, the rapid increase in locomotion probability from Anxa1+ stimulation persists even without consistent precise temporal alignment to onsets, in line with a moment-to-moment modulation of movement probability, while the reduction of IBI from Calb1+ stimulation only occurs with consistent precise temporal alignment to onsets, suggesting a requirement for Calb1+ dopamine to coincide repeatedly with a particular movement to observe a reinforcement-like effect.

## Discussion

Numerous functions have been ascribed to the dopamine system, with the literature filled with studies concluding that, “Dopamine does X”, while others argue that instead, “Dopamine does Y”. Confounding such conflicting conclusions, or perhaps leading to them, has been the idea that there exists a single, overarching function of dopamine waiting to be discovered. However, an alternative idea posits that there is no single overarching function for dopamine in the mammalian brain and, instead, the dopamine system is made up of multiple subsystems, each composed of different subtypes of dopamine neurons that are embedded in different circuits that have different behavioral functions. Support for this idea is growing, with recent research establishing dopamine neuron subtypes defined by molecular expression patterns^47–49,43,50,15^ with unique soma locations^16,33,36,43,51^, projection patterns^34,36,52–54^, circuit motifs^39,55–59^, and behavioral functions^1,16,38,52,53,60^. Since earlier studies were performed without knowledge of this underlying (genetic) organization, different dopamine subsystems were likely interrogated due to differences in the specific neurons that were labeled or in the anatomical location of stimulation and recording, thus generating different functional interpretations for what was thought to be a homogenous dopamine system. Therefore, by considering this underlying (genetic) logic, a new generation of experiments may be able to reconcile previously conflicting results regarding the role of dopamine in behavior.

Here we provide an early test of this approach by asking whether genetically defined dopamine subpopulations can resolve a specific ongoing controversy related to dopamine’s role in movement. Specifically, previous research using non-specific dopamine neuron optogenetic activation arrived at different conclusions, some finding slower reinforcement of movements^3,4^ and others finding rapid modulation of movements^1,2^. Here, we discovered that subpopulation-specific activation of Anxa1+ or Calb1+ SNc dopamine neurons produced dissociable effects on self-initiated locomotion, with Anxa1+ stimulation rapidly increasing moment-to-moment locomotion probability (**Fig. 2, Supp. Fig. 2-4**), as seen in some of the prior studies^1,2^, while Calb1+ stimulation decreased the time to future action through a reinforcement-like effect (**Fig. 3, Supp. Fig. 4-5**), similar to the other prior studies^3,4^. Indeed, while these prior studies used TH or DAT promotors to grain broad access to dopamine neurons, in retrospect, it is now appears likely that differences in methodology led to (inadvertent) biases in stimulation toward specific subpopulations, likely including the Anxa1+ and Calb1+ subpopulations studied here. For example, Howe et al. stimulated dopaminergic axons in the dorsal-most striatum, a region preferentially innervated by Anxa1+ neurons^16,37^, while Da Silva et al. 2018 stimulated in the SNc, but found that the placement of their fiber led to stimulation of mostly movement-responsive SNc neurons that increased their firing at movement onset, a functional pattern seen in Anxa1+ neurons^16,18^. Conversely, Markowitz et al. 2023, though stimulating axons in DLS, appear to have targeted a depth with prevalent Calb1+ (or other dopamine subpopulation) axons and more ventral than the Anxa1+ projection region^37^. Similarly, Coddington et al. 2018 targeted the medial SNc^5^, but largely stimulated dopamine neurons that decreased their firing at movement onset, a functional pattern seen in Calb+ neurons^16^.

Since these previous studies likely activated multiple subtypes simultaneously, our results here would not be expected to reproduce their effects exactly. Our Anxa1+ stimulation result of rapidly increasing moment-to-moment locomotion probability is quite similar to previous findings^1,2^. However, we contrast this with the effect of Calb1+ stimulation, which we roughly equate to the slower “reinforcement-like” effects of other studies^3,4,13^. While pooling all non-rapid dopamine effects into a “reinforcement-like” comparison group was convenient for our rapid vs non-rapid effects focus here, it overlooks the rich variety of timescales over which dopamine has been found to influence future behavioral selection and action probability^10,28,29^. This is part of a more recent shift in the interpretation away from the (classical reinforcement) idea that dopamine creates long lasting value representations by default and toward the idea that dopamine can regulate behavior on multiple timescales^61,62^, only some of which correspond to classical reinforcement^3,28^. For example, recent work has emphasized dopamine’s role in regulating ongoing action selection, motivational state, and behavioral policy on timescales shorter than classical reinforcement learning^10,63,64,3,11,65^, whereas dopamine has also been found to generate persistent learned behavioral changes lasting hours to days or longer^3,6,23,66^. Since here we found that Calb1+ stimulation reduced the time to the next movement over the ∼10s of seconds timescale, but only found a weak cumulative effect over trials throughout sessions (**Supp. Fig. 6**), our results are more consistent with the former class of short-timescale action-selection effects. More formally, based on recent models^3,67^, our Calb1+ stimulation effect could be interpreted as short-timescale dopamine-dependent policy modulation or action-selection bias rather than reinforcement learning per se. Our findings raise the intriguing possibility that different dopamine subtypes contribute preferentially to behavioral regulation at distinct timescales. While Calb1+ stimulation effects appear most consistent with the timescale of action-selection or policy-modulation, future experiments will be required to determine whether other dopamine subtypes contribute to more persistent forms of reinforcement and value learning.

Our findings are inconsistent with the idea that aberrant over-stimulation underlies observations that dopamine can rapidly modulate movements^3,5,14^. In fact, here we show that stimulation above the endogenous dopamine level actually abolishes the effect of Anxa1+ stimulation to increase moment-to-moment locomotion probability rapidly (**Supp. Fig. 4**). How then can we understand results from previous studies showing rapid effects on movement from over-stimulation? Coddington et al.^5^, for example, recorded and stimulated from medial SNc, which is enriched with Calb1+ dopamine neurons, and found that stimulation calibrated to reward evoked dopamine levels supports (reinforcement-like) motor learning but does not rapidly modify movement. However, a (rapid) effect on movement was observed when the stimulation power was increased beyond the endogenous reward evoked level in the Calb1+ projection region. Based on our results here, we can speculate that this higher level of stimulation was sufficient to activate more distant Anxa1+ cell bodies in the SNc or that the now increased Calb1+ stimulation led to dopamine spillover into the Anxa1+ projection region in the striatum. In either case, overstimulation of a region predominated by Calb1+ cell bodies could have led to dopamine release in the Anxa1+ target region reaching endogenous signaling levels sufficient to lead to rapid movement effects. Thus, calibrating stimulation parameters in a mixed-subpopulation manner is unlikely to accurately reflect the endogenous contribution of each subpopulation. When genetic subpopulations are stimulated indiscriminately, the evoked transient in the recorded striatal region is a weighted sum of multiple subpopulation contributions, and it is difficult to determine the weight contributed by each subpopulation. Similarly, optogenetic inhibition of mixed populations likely produces moderate decreases in dopamine release from multiple subpopulations simultaneously, and if no single subpopulation is sufficiently silenced, the specific behavioral deficit associated with that subpopulation’s loss may not reach the threshold of detection, potentially explaining why some inhibition studies found no rapid effects on movement^9^. While our approach also recorded dopamine release at the regional level rather than from isolated subpopulation specific axons, we selected regions that are most differentially innervated by Anxa1+ or Calb1+, and confirmed their regional specificity (**Fig. 1c**).

The SNc contains far more molecular diversity than the two subpopulations we studied here, with recent high-resolution spatial transcriptomic atlases resolving roughly 20 molecularly distinct midbrain dopamine neuron clusters^43,50^. The causal functions of nearly all these clusters remain untested and investigating their causal roles in behavior may help parse the wide spectrum of functions that dopamine stimulation has produced across studies, such as kinematic changes^8,68^ and other effects that have been difficult to fit into the traditional action reinforcement framework (as discussed above). For example, the Vglut2+ subpopulation, which projects to the tail of the striatum and robustly responds to aversive stimuli^16,37^, has already shown evidence of specialized function in threat-avoidance through tail-projecting axon stimulation^69^, and intersectional genetic access to this subpopulation could provide additional insights. Further, it is possible that different dopamine subtypes play similar or overlapping causal roles in behavior. For example, Tang et al. 2023^4^ stimulated VTA neurons, which are associated with reward processing and value coding and found an action reinforcement-like effect. Markowitz et al. 2023, though stimulating the axons in DLS and likely biased their stimulation to Calb1+ axons, likely also labeled and stimulated dorsal-projecting VTA dopaminergic axons, further potentially explaining why their results, like those of Tang et al., were more consistent with action reinforcement-like effects rather than rapid movement modulation. Importantly, even the subpopulations studied here likely have additional functions beyond what we have described, which could be revealed by behavioral studies under different conditions, such as during motor learning^18^. Chemogenetic inhibition of Calb1+ neurons, for example, impairs retention of learned motor skills and disrupts associative learning while sparing initial motor execution^40,41^, consistent with the reinforcement-like effect we found from Calb1+ stimulation. Regardless, our findings take advantage of a new approach for teasing apart the multitude of functions of the dopamine system and highlight the need to avoid statements such as “Dopamine does X”, and replace them with statements such as “Dopamine subtype X, does Y”.

While functional recordings can reveal behavior tuning of particular neurons or groups of neurons, such as the dopamine subpopulations studied here, it is important to remember that while such correlations can sometimes predict causal relationships, correlation does not always equal causation. Our findings here highlight both of these potential outcomes. For example, prior fiber photometry recordings discovered that Anxa1+ and Calb1+ dopamine neurons displayed rapid signaling at movement accelerations and decelerations, respectively^16^. Further, these prior recording studies found a lack of reward responses in Anxa1+ dopamine neurons, but robust reward responses in Calb1+ neurons. Such correlations suggested possible causal pro-motor versus anti-motor dichotomy roles for these two subpopulations in movement, and further suggested that Anxa1+ dopamine neurons would not be causally involved in reward based reinforcement learning. Our finding that Anxa1+ stimulation rapidly increases locomotion probability is consistent with such a pro-motor interpretation. And our finding that Anxa1+ stimulation does not reinforce future actions is consistent with its lack of reward-related signaling^16,18^. This later point is also supported by a recent study demonstrating that Anxa1+ dopamine neurons are not sufficient to reinforce operant behavior in an optogenetic self-stimulation paradigm^18^, placing this subpopulation further outside the classical action-outcome framework. Our Calb1+ stimulation, on the other hand, did not result in rapid decelerations or a decrease of locomotion probability, which is inconsistent with the anti-motor interpretation. However, decelerations are not always associated with stopping and can instead occur at key behavior transition time points, such as transitions between different movement states^3^. Therefore, the previously observed Calb1+ deceleration functional correlation may reflect a corollary signal marking transitions between movement states, with the underlying function being policy modulation or action-selection bias rather than rapid gating of deceleration per se. Thus, our research disambiguates the subpopulation specific behavioral correlation of rapid signaling from its causal functions, which appear to operate on fundamentally distinct timescales^28,70^. Our research also highlights the importance of the timing of dopamine transients for their causal roles in behavior^32^. This is evident from our finding that Anxa1+ stimulation leads to an increase in movement probability on the sub second timescale (**Fig. 2i**). The reinforcement-like effect of Calb1+ stimulation also requires precise timing since a dopamine transient and a particular movement must co-occur in time for proper credit assignment. Further evidence of the importance of timing can be seen in our open-loop experiments in which randomly timed Calb1+ stimulation did not change the timing of (future) movement onsets (**Fig. 4k-l**).

Finally, studying the distinct functions of genetically defined dopamine subpopulations is gaining interest due to the growing evidence that these subpopulations are differentially vulnerable in Parkinson’s disease (PD)^71,51,72,73,33,74,75^, including recent research identifying Anxa1+ (or predicted Anxa1 populations in snRNAseq datasets) and Calb1+ neurons specifically as selectively vulnerable and resilient, respectively, in mouse PD models and human postmortem tissue^17,18,39,43,76,77^. Rather than treating PD symptoms as stemming from uniform dopamine neuron loss, understanding the distinct functions of each subpopulation allows us to begin thinking about the consequences of losing specific functions of the dopamine system at different rates during disease progression, including the possibility that intact signaling from resilient subpopulations could become maladaptive. For example, our functional results here predict that one impact of the selective degeneration of Anxa1+ dopamine neurons would be to remove a moment-to-moment gating-like signal for movement, possibly reducing movement transitions or producing slowed and shortened movements. Signaling from the resilient Calb1+ population might then continue to produce a reinforcement-like effect, but it would be making progressively slower and shorter movements occur with shorter latency, resembling the early clinical presentation of bradykinesia^78^ (Schematic model in **Supp. Fig. 7**). Consistent with this prediction, recent studies using either Anxa1+ dopamine neuron silencing or PD models in which few Anxa1+ neurons survive, found a reduction in the prevalence of high-speed behavioral motifs^18^ and a shifted distribution of locomotion speeds toward lower velocities^17^.

However, other studies argue that it is the overall loss of dopamine that leads to movement deficits, rather than rapid, phasic transients^9,32^ (though see^79^), and therefore future work will be needed to determine whether it is the loss of properly-timed dopamine transients, the loss of overall dopamine tone, or both (see **Fig. 1j,k**) that underlies the specific movement effects seen in these recent Anxa1+ experiments^17,18^. Ultimately, we and others have only started to characterize a few of the 20 molecularly distinct midbrain dopamine subtypes resolved by transcriptomics^43^. Understanding the functions of the remaining subtypes, potential heterogeneity within them, and ultimately combinations of them, will be essential to understand how their collective signaling shapes movement and how disruption of varying amounts of these subtypes could underpin the heterogeneity of symptoms that are observed in Parkinson’s disease.

## Methods

### Animals

All experimental procedures were approved by the Northwestern Animal Care and Use Committee. Cre mouse lines were maintained heterozygous by breeding to wild-type C57BL6 mice. The Th-Flpo line was maintained homozygous. The Anxa1-iCre lines were generated at Northwestern University by the Transgenic and Targeted Mutagenesis Laboratory^16^. Mice were genotyped using the same primers as previously reported^16^. Both males and females were used for all experiments (for closed-loop experiments, three males, four females for Anxa1-stim group; four males, one female for Anxa1-control group; six males, three females for Calb1-stim group; three males, two females for Calb1-control group. For open-loop experiment, three males, five females for Anxa1-group; two males, five females for Calb1-group.). Mice were kept on a reversed 12 h:12 h light:dark cycle in humidity- and temperature-controlled rooms; experiments were performed during the night cycle. Adult mice were used for viral injections at 2– 4 months of age.

### Stereotaxic Surgery

Adult mice (2-4 months old) were anesthetized with isoflurane (5% at induction and 1–2% for maintenance) and placed in a stereotaxic frame. Body temperature was maintained with a heating pad, eyes were protected with ophthalmic ointment, and analgesics (Buprenorphine-ER 0.02mL, 1mg/kg; lidocaine 0.1% in saline, 0.1mL, both administered s.c.) were administered pre-op. Three craniotomies 0.5 to 1 mm in diameter were drilled over the left and right substantia nigra and the right rostral striatum (see coordinates for each cohort below). All anterior-posterior and medial-lateral coordinates are given relative to bregma; dorsal-ventral coordinates are given relative to the dura surface.

For Anxa1+ experiments, the nigral craniotomies were centered at −3.1 mm AP, ±1.55 mm ML, and the striatal craniotomy at +0.5 mm AP, +1.8 mm ML. A total of 0.4 μl of pAAV-Ef1a-con/fon-ChRmine-oScarlet-WPRE (Addgene 137159-AAV8, titer 2.20 × 10^13^ vg/ml), diluted 1:1 in PBS, was pressure injected through a pulled glass micropipette into the SNc at four depths, −3.8, −4.1, −4.4, and −4.7 mm DV, with 0.1 μl per depth. During the same surgery, 0.15 μl of pAAV-hSyn-GRAB-DA3m (WZ-Biosciences, 20231227, titer ≥ 2.3 × 10^13^ vg/ml), diluted 1:2 in PBS, was injected into the striatum at −1.9 mm DV. Following injections, a 4 mm long, 400 μm diameter optic fiber (TFC_400/430-0.66_4.0mm_TS3.0_C60, Doric Lenses) for optogenetic stimulation was implanted through the same craniotomy just dorsal to the SNc (one fiber for each hemisphere, 2 SNc stimulation fibers total), and a 2mm long, 200 μm diameter optic fiber (MFC_200/250-0.66_2.0mm_ZF1.25(G)_FLT, Doric Lenses) for fiber photometry was implanted in the dorsal striatum. The fibers and a custom-made metal headplate were secured to the skull with Metabond (Parkell). Behavioral training began 3 weeks after surgeries, and experiments began at least 4 weeks after surgery to allow for viral expression. Calb1+ experiments followed the same procedure with three changes: the striatal craniotomy was centered at +0.5 mm AP, +1.4 mm ML, striatal GRAB-DA3m injections were made at −2.8 mm DV; nigral injections were made at ±1.6 mm ML to limit spillover into the neighboring VTA; and the striatal optic fiber was 3 mm long (MFC_200/250-0.66_3.0mm_ZF1.25(G)_FLT, Doric Lenses). Control mice underwent the same surgery procedures as their respective stimulation group and received the same volume, dilution, and injection coordinates of a virus expressing oScarlet without ChRmine (pAAV-Ef1a-con/fon-oScarlet, Addgene 137136-AAV8, titer 1 × 10^13^ vg/ml).

For acute fiber photometry recordings **(Fig. 1c)**, striatal fibers were not implanted. Instead, the striatal recording site was marked on the surface of the Metabond (during the injection surgery) for later access. Four weeks after injection, mice were anesthetized again and a craniotomy 1 mm in diameter was drilled through the Metabond and skull at the marked location, leaving the dura and cortex intact. The craniotomy was then sealed with Kwik-Sil between recordings (World Precision Instruments). (detailed protocol see: https://www.protocols.io/view/surgical-procedures-for-simultaneous-optogenetic-m-e6nvwd6qdlmk/v1).

### Fiber Photometry and Optogenetics Setup

A custom-made photometry setup, based on a previously published design^16,76^ was used for recording. Blue excitation light (470-nm LED, Thorlabs, M470F3) and purple excitation light (for the isosbestic control) (405-nm LED, Thorlabs, M405FP1) were each passed through a corresponding filter (Semrock, FF02-472/30-25 and Semrock, FF01-406/15-25) and combined with a dichroic mirror (Chroma Technology, T425lpxr). The two excitation wavelengths were alternated at 100 Hz using a waveform generator (FY8300S, FeelElec). The combined excitation light was reflected by a dichroic mirror (Chroma Technology, T505lpxr), then by a 585 nm long-pass dichroic mirror (Chroma Technology, T585lpxr) and was focused and coupled to a fiber-optic patch cord (MBP_400/430/3000-0.57_1m_FCM-2xZF1.25(F), Doric Lenses), which connected to the implanted fiber cannula, such that a power of 0.5 mW emanated from the cannula tip. Green fluorescence returning through the patch cord was separated from excitation light by the two dichroic mirrors (Chroma Technology, T505lpxr and T585lpxr) and further filtered (Semrock, FF01-540/50-25) before detection using a GaAsP PMT (H10770PA-40, Hamamatsu; signal amplified using Stanford Research Systems SR570 preamplifier).

For optogenetic stimulation, a red LED light for opto-stimulation (LEDFRJ_635, Doric Lenses) was coupled to a branching bundle fiber-optic patch cord (BBP(2)_400/430/1100-0.57_1m_SMA-2xZF1.25_LAF, Doric lenses) and connected to the implanted fiber-optic cannulas. Stimulation consisted of 5 s trains of 8 ms pulses delivered at 6 Hz^1^, at 0.1 mW for Anxa1+ and 1mW for Calb1+ stim groups, measured at the cannula tip. Train frequency, power, and duration were defined as complex waveforms in Doric Studio software (Doric Lenses), and individual trains were triggered by custom LabVIEW scripts (see closed-loop and open-loop stimulation below). LED powers at the tip of the cannula were measured with a digital power meter (PM100D, ThorLabs). A DigiData data acquisition system (Axon Digidata 1550B, Molecular Devices) was used to record and synchronize fluorescence and optogenetic light triggers at a sampling rate of 2 kHz.

### Fiber Photometry Signal Pre-Processing

Simultaneous traces of optogenetic stimulation triggers, treadmill velocity, green fluorescence (520 nm), excitation light function generator, and camera triggers were collected as times series at 2 kHz from the DigiData as ABF files. The files were then loaded into MATLAB and analyzed using custom scripts similar to previously described^16,76^. The 470-nm and 405-nm excited fluorescence was first separated in time based on function generator signals and then all traces were re-binned at 100 Hz. The fluorescence trace generated from 470 nm excitation was used for functional measurements, while the non-functional fluorescence trace generated from 405 nm excitation (isosbestic point) was used as a control for movement artifacts, therefore, each trace was analyzed separately. Raw fluorescence traces first underwent correction procedures to eliminate background fluorescence and slow drifts. Background fluorescence was estimated from cortical recordings in which no GRAB-DA3m was expressed, and was expressed as a fixed percentage (85%) of the sliding baseline, defined as the 8th percentile of total fluorescence within a 20 s sliding window (applied over the full recording). This background estimate was subtracted from the 470 nm and 405 nm traces independently. The background-subtracted traces were divided by a new sliding baseline (newly defined as the 8th percentile of the background-subtracted trace using a 20-s sliding window). To calculate the ΔF/F, the normalized traces were then converted to % ΔF/F by subtracting the baseline (defined as the 8th percentile of the whole trace) and dividing by it.

### SCH23390 Experiments (Figure 1i-m)

#### Experimental design

Control-group mice expressing GRAB-DA3m (Anxa1 cohort, DLS, n = 5; Calb1 cohort, MS, n = 5) were recorded in two sessions on separate days: one with saline and one with SCH23390 (5 mg/kg, i.p.^45^). Each session began with 5 min of baseline photometry recording, after which the mouse received the injection and photometry recording continued for a further 20 min.

#### Acquisition and preprocessing

The GRAB-DA3m photometry signal was acquired using the photometry system described above (see Fiber Photometry Setup). The first 90 seconds of recording was discarded because of the rapid photobleaching. Saline and SCH23390 recordings from the same mouse were truncated to the duration of the shorter session. Recording sessions following saline injections were baseline corrected in the same way as described above (see photometry Signal pre-processing). Since baseline correction with a sliding baseline would follow, and thereby remove, a sustained drop in fluorescence caused by the antagonist, the SCH23390 session recording was not divided by its own sliding baseline. Instead, it was divided by the saline session’s initial baseline from the same mouse, smoothed with a 200-s moving median and shifted by a constant so that it matched the SCH23390 session’s own baseline during the first 15 sec of the recording (before any SCH23390 effects). To calculate the ΔF/F, these traces were then converted to % ΔF/F by subtracting the baseline (defined as the 8th percentile of the whole trace in the saline session) and dividing by it.

For each mouse and session, mean ΔF/F was compared between the pre-injection (0-60s) and post-injection (1440-1500s) windows (**Fig. 1k, m**). The post-injection window was selected based on the half-life of SCH23390^80^. Because ΔF/F in both sessions was referenced to the saline session’s F₀, the post-injection ΔF/F in the SCH23390 session measures how far fluorescence fell below the 0% baseline. Mean ΔF/F ± s.e.m. is reported across mice and the mean ΔF/F across the SCH23390 recordings (post-injection) was used as the antagonist-defined (no dopamine bound) baseline for later calibration.

### Blue Light Control Experiment (Supp. Fig. 1)

#### Experimental design

We tested whether the 470 nm GRAB-DA3m photometry excitation light activates ChRmine and evokes dopamine release in the striatum. We recorded one mouse from each stimulation group (Anxa1, n = 1 mouse; Calb1, n = 1 mouse; one session each) in the striatum through the fiber implant used for photometry. Continuous 470 nm (blue) LED light at 0.05mW at the fiber tip was used throughout the session as baseline photometry excitation. On to this baseline, 10-ms pulses stepped the 470 nm power up to 0.5mW (the excitation power used in our standard photometry recordings in all other sessions) using a waveform generator (FY8300S, FeelElec). These 10-ms, 470 nm (blue), 0.5mW pulses (delivered through the recording fiber in the striatum) were interleaved with 10-ms, 0.5mW, 635 nm (red) LED light pulses (delivered through the stimulation fiber into the SNc). Blue pulses were delivered every 5 s and red pulses every 6 s. GRAB-DA3m fluorescence was acquired using the same photometry system described above (see fiber photometry setup), but at 10 kHz. Isosbestic control at 405nm was not included in this experiment.

#### Signal processing

We down sampled recordings by binning to 1 kHz (10 bins). The fluorescence trace was baseline-corrected and converted to ΔF/F in the same way as described above (see fiber photometry signal processing.) Red and blue light pulses were detected using TTL signals (indicated as arrows in **Supp. Fig. 1a, d**). Because the intervals of the two light sources differed, the relative timing of red and blue pulses drifted across the session. Red and blue pulses with onsets less than 0.2 s apart were both excluded so that no trial contained responses from light of the other color.(4 pulses in Anxa1 recording and 7 pulses in Calb1 recording).

#### Analysis

For light-pulse triggered average traces (**Supp. Fig. 1b, e**), ΔF/F was aligned to each light onset (−0.05 to 0.15 s) and averaged across trials (mean ± s.e.m.). For each trial, we also averaged ΔF/F over a pre-pulse window (−0.05 to −0.01 s) and a post-pulse window (0.11 to 0.15 s). Pre and post average ΔF/Fs were compared with a two-sided Wilcoxon signed-rank test, separately for red and blue light in each mouse (**Supp. Fig. 1c, f**).

### Histology

After the last recording, mice were perfused transcardially with PBS (Thermo Fisher Scientific) and then 4% paraformaldehyde (PFA) (Electron Microscopy Sciences). Brains were stored in PFA at 4 °C overnight and then transferred to 30% sucrose (Sigma-Aldrich) for at least 2 d before sectioning. Coronal slices (50 μm thick) were cut on a freezing microtome and stored at 4 °C in PBS. Images of SNc and striatum were acquired on an Olympus or Keyence slide scanner (VS120 or BZ-X810, respectively) for verification of injection accuracy and fiber placement. 2 Calb1 mice were excluded from analysis because of significant ChRmine spillover into the VTA.

### Closed-Loop Stimulation with Online Detection of Movement Onset

Closed-loop control was implemented in LabVIEW 2021 (National Instruments) using an NI-DAQmx data acquisition board (PCI-6259, National Instruments).Treadmill velocity was read from the rotary encoder as an analog voltage on a single analog-input channel, acquired one sample per iteration in a continuously running software-timed loop at 1 ms per iteration. On each iteration, the encoder voltage was offset-corrected against the resting voltage and added to two running buffers: a short buffer of 100 samples, whose mean tracked instantaneous velocity over the preceding 100 ms, and a long buffer of 1000 samples, whose mean tracked recent velocity over the preceding 1 s.

A movement onset was defined when two conditions were met simultaneously: the absolute value of the long-buffer mean fell below the velocity threshold, indicating the animal had been at rest, and the short-buffer mean exceeded that same threshold, indicating the start of a movement. Requiring both ensured that triggers occurred only at transitions out of rest, and not during ongoing movement. The threshold was set to a voltage corresponding to 0.03 m/s.

On each detected onset, the program drew a pseudorandom number uniformly from 0 to 1 and compared it with a fixed stimulation probability of 0.65. Draws below this value produced a stim trial, in which a digital output line was set high for 5 s, triggering the complex wave in Doric Studio (see Fiber photometry and optogenetic setup); draws above this value produced a catch trial, in which no light was delivered. A second digital output line was set high for 5 s on every detected onset (both stim and catch) and was recorded alongside the photometry and velocity signals so that both trial types could be identified offline with identical timing. Three animals did not have this second signal recorded at the time of recording, and this signal was obtained offline by running a simulator with the same conditions. Movement onset detection was suspended while this line was high, so that no onset could be triggered within 5 s of a preceding one. Because this lockout was applied to every detected onset regardless of whether light was delivered, stim and catch trials were subject to the same minimum inter-trial interval of 5 seconds. The same program with the same detection criteria and stimulation probability was used for Control-group animals.

### Analysis of Closed-Loop Stimulation Effects on Locomotion Probability (Fig. 2)

#### Locomotion detection

Treadmill velocity (m/s) traces were down sampled from 2kHz to 100 Hz (see photometry signal preprocessing). Mean velocity within a 1-s sliding-window was calculated across the trace and windows with a mean greater than 0.03 m/s were identified. A locomotion period was defined as a period in which all included 1 s sliding windows had a mean velocity above this threshold (0.03 m/s). Locomotion periods separated by sub-threshold gaps shorter than 0.5 s were merged into one longer period (including the gap period). These procedures produced a binary locomotion state for every time point.

#### Triggered average of absolute acceleration (**Fig. 2e, l**)

Acceleration was computed as the time derivative of the velocity traces after smoothing velocity with a 60-ms moving median filter. The absolute value of the resulting acceleration trace was taken and this absolute acceleration trace was normalized to the peak during each session’s catch-trials. Trial start triggered averages of absolute acceleration were generated with a window from −2 to 10 s around onsets and were pooled across sessions and animals separately for stimulated trials, catch trials, and all trials from control animals. Control traces were normalized to their own sessions’ catch trials. Traces were shown as mean ± s.e.m. across trials. For each trial, normalized absolute acceleration was integrated over the 5-s stimulation window (0–5 s after onset; units: normalized acceleration × s) and pooled across sessions and mice to generate histograms (**Fig. 2g, n**, 0.2-unit bins; percentage of trials per group).

#### Comparison of absolute acceleration distributions (**Fig. 2f, m**)

Integrated absolute acceleration of stimulated and catch trials were compared with a shuffle test on the difference between their empirical cumulative distribution functions (ECDFs). The test statistic was the area between the two ECDFs. To build a null distribution, trial labels (stim and catch) were randomly shuffled in time, keeping the number of trials in each group fixed, and the statistic was recomputed after each shuffle. This was repeated 10,000 times. The p value was defined as the fraction of shuffled statistics greater than or equal to the observed statistic.

#### Binary locomotion probability (**Fig. 2h,o**)

A trial was classified as a locomotion trial if any locomotion period occurred within the first 1 s after trial onset. For each session, we computed the fraction of stimulated and of catch trials classified as locomotion trials. Sessions needed at least 3 trials per condition to be included in the analysis (all sessions met this criteria and were included). Stimulated and catch proportions were compared with a two-sided Wilcoxon signed-rank test across sessions. In **Figs. 1g,h, 2b-d**, this same definition was also used to classify onsets as locomotion onsets (if any locomotion period occurred within the first 1 s after movement onset) or no-locomotion onsets (no locomotion period occurred within the first 1 s after movement onset).

#### Continuous locomotion probability (**Fig. 2i,p**)

For each session and condition, locomotion probability at each time point from −2 to 10 s around trial onsets was defined as the fraction of trials in the locomotion state (a locomotion period). We analyzed the difference between the stimulated locomotion probability and catch locomotion probability curves using a cluster-based permutation test^81^. At each time point, a one-sample t statistic was computed on the paired differences between stim-trials and catch-trials across sessions. Clusters were defined as periods of consecutive time points at which the paired t test resulted in p < 0.05, and each cluster’s mass was the absolute value of the summed t values within the cluster. The null distribution came from 5,000 permutations, each flipping the sign of every session’s whole difference curve at random and keeping the largest cluster mass. The final p value was the fraction of permutations with shuffled mass greater than or equal to the observed mass, and clusters with p < 0.05 were considered significant.

#### Locomotion duration (**Fig. 2j, q**)

Locomotion duration was the total time spent in a locomotion periods within a fixed 0–7 s window after trial onset. Trials with locomotion throughout the window were assigned 7 s regardless of how long the bout continued afterwards. Session-mean locomotion durations were compared between conditions with a Wilcoxon signed-rank test. For further visualization, trials were pooled across sessions and grouped into 1-s bins based on total duration (0–1 s, …, 6–7 s; the last bin includes trials with locomotion during the entire window, **Supp. Fig. 3a, c**).

#### Acceleration between bouts with matched locomotion duration (Fig. 2k, r, Supp. Fig. 3e, f)

Within each locomotion-total-duration bin (0–7 s after onset as above), peak normalized absolute acceleration and mean normalized absolute acceleration were compared between stimulated and catch trials (stimulated and catch trials were compared only within bins, so that every comparison was between trials containing the same duration of locomotion) with a two-sided Wilcoxon rank-sum test. Significance was Bonferroni-corrected across bins (p< 0.05 / number of bins tested).

#### Stim-vs-catch locomotion probability over session time (Supp. Fig. 3b, d)

To test whether the effect of stimulation on locomotion changed over the course of a session, each trial was assigned a normalized session time. A value of 0 was start of the session’s first included trial, and 1 was the end of the session. Each trial was classified as a locomotion trial or not, using the same method as the binary locomotion probability (a locomotion period overlapping the first 1 s after onset, as above). Trials were pooled across all sessions and animals before they were divided into four bins based on normalized session time with equal numbers of trials (stimulated and catch combined; bin edges at the quartiles of the pooled normalized times). Within each bin, locomotion probability was computed separately for stimulated and catch trials and plotted with 95% Wilson score confidence intervals. Stimulated and catch trials were compared in each bin with Fisher’s exact test on the 2 × 2 table (condition × locomotion outcome). P values were corrected across bins with the Benjamini–Hochberg procedure, with an adjusted p < 0.05 counted as significant.

#### Robustness of the locomotion classification (Supp. Fig. 2)

To test the robustness of the difference in locomotion probability between stimulated and catch trials across classification parameters, we repeated the binary locomotion probability analysis described above while varying the two parameters that defined locomotion periods: the velocity threshold applied to the sliding-window mean (0.02–0.15 m/s in 0.01 m/s steps) and the length of the sliding window (0.25, 0.5, 0.75, 1, 1.5 and 2 s). The trial label window (0–1 s after onset) and the included trials were kept fixed. For each of the 84 combinations, locomotion periods were relabeled in every trial and per-session locomotion probabilities were recomputed for stimulated and catch trials (as in **Fig. 2h**). The two conditions were compared across sessions with a two-sided Wilcoxon signed-rank test, and effect size was given as Cohen’s d. Parameter combinations with fewer than 3 sessions containing both trial types were not tested. The parameters used throughout the analysis (threshold 0.03 m/s, 1-s window) were marked on each plot.

### Analysis of Closed-Loop Stimulation Effects on Inter-Bout Intervals (Fig. 3)

#### Defining Inter-bout interval (IBI)

For each trial, the IBI was the time from the movement offset (defined below) of the current trial to the onset of the next trial. No IBI was defined for the last trial of each session, and the last trial was excluded from the analysis. In rare cases, trials were triggered after very brief pauses. Because such pauses reflect a brief deceleration during an ongoing movement rather than a true return to rest, these trials had no clear movement offset and no clear IBI, and therefore were excluded. This affected only a small fraction of trials, and at a similar rate in stimulated and catch trials. Sessions were included if their median catch-trial IBI was between 5 and 60 s, to exclude sessions in which the animal was running little (very long IBIs) or running almost continuously (very short IBIs): Anxa: 12 of 14 sessions retained, from 6 animals; Calb: 15 of 16 sessions retained, from 9 animals.

#### Movement offset detection

For locomotion trials, movement offset was defined as the end of last locomotion period starting within the 5 sec after trial onset. For no-locomotion trials, movement detection was performed during the 5 sec stim period (to identify movement offsets) as follows. Movement was detected with a double-threshold rule applied to the absolute velocity. A sample entered the movement state when absolute velocity exceeded 0.03 m/s and remained in it until absolute velocity fell below 0.01 m/s. Single, isolated samples classified as movement, with no other movement samples within ±2 samples, were reclassified as rest. A stretch of rest was retained only if it lasted at least 0.5 s; shorter rest periods between movements were merged into the surrounding movement state. Movement offsets were then defined as the last movement sample within the 5 sec stim period. If no movements were detected in this period, then the movement offset was defined as the start of the stimulation period.

#### IBI comparisons (Fig. 3b,c,e,f)

For each session, the median IBI of stim and of catch trials was computed, and the two were compared across sessions with a two-sided Wilcoxon signed-rank test. To compare the full IBI distributions (**Fig. 3d,g**), each IBI was normalized to the session range to account for the variability in overall IBI between sessions: (IBI − session minimum IBI) / (session maximum IBI − session minimum IBI) × 100. Normalized IBIs were pooled across sessions and compared with the ECDF shuffle test described above (area between the two ECDFs; 10,000 shuffles).

#### Cumulative IBI distribution **(Fig. 3h, i)**

To compare the time-course of IBIs between stim and catch trials, we computed per-session cumulative IBI distributions. For each session, and separately for stim and catch trials, we calculated the fraction of trials whose next trial onset had occurred by time *t* after IBI onset, i.e., the fraction with IBI ≤ *t*. This fraction was evaluated in every time point from 0 to 60 s (averaged across sessions; mean ± s.e.m.). Stim and catch distributions were compared with the cluster-based permutation test described for continuous locomotion probability above (5000 permutations), applied to each session’s stim-minus-catch difference.

#### Robustness of the session inclusion criteria (**Supp. Fig. 5**)

To test the robustness of the IBI results across different inclusion criteria, we repeated the comparisons over a grid of median catch IBIs with a range of lower (0–10 s in 1-s steps) and upper (30–100 s in 5-s steps) bounds. For each pair of bounds, we included the sessions whose median catch IBI fell within that range and compared stimulated and catch median IBIs with a two-sided Wilcoxon signed-rank test (as in **Fig. 3b,e**). Effect size was given as Cohen’s d and as the median percentage change ((stimulated − catch) / catch × 100). Pooled and normalized IBI distributions were also compared with the ECDF shuffle test (1,000 shuffles per pair of bounds). Bound pairs leaving fewer than 3 sessions were excluded. The bounds used throughout the analysis (5 and 60 s) were marked on each plot.

#### Continuous locomotion probability over session time (Supp. Fig. 6)

Locomotion state of each session was divided into 200 bins based on normalized session time. For each session, we computed the fraction of samples within each bin during which the animal was in the locomotion state. Traces were shown as the mean of these fractions across sessions in each group (± s.e.m. across sessions, **Supp. Fig. 6a-d**), with a dashed line marking the overall mean. To describe the trend over the sessions, we computed the Spearman rank correlation between the across-session mean curve and normalized session time (ρ, n = 200 bins) and performed a shuffle test with 1,000 shuffles. On each shuffle, every session’s sequence of bin fractions was circularly shuffled in time at random, the rotated sessions were averaged, and ρ was recomputed. The final p value was the fraction of permutations with |ρ| greater than or equal to the observed |ρ|, and p < 0.05 were considered significant.

### Analysis of Open-Loop Stimulation (Fig. 4)

Movement onset/offset and locomotion bouts were detected as described for the closed-loop experiments, with the same parameters. As a control for each session, we generated shuffle trials: random time points with no stimulation, equal in number to the stimulations in that session. Shuffle onsets were drawn at random from all time points at least 10 s from any stimulation onset (5-s stimulation plus a 5-s buffer, on both sides) and at least 5 s from one another random time point. Because open-loop stimulation was delivered regardless of behavior, some stimulations arrived while the animal was already in a locomotion period. Trials (stimulated or shuffle) with onsets falling within a locomotion period that had already lasted at least 0.5 s were excluded. All remaining trials were included: those at rest at the start of the trial, and those within the first 0.5 s of a locomotion period (initiating locomotion at the start of the trial). The proportion of included trials that were initiating locomotion at the start of the trial was similar for stimulated and shuffle trials (3% vs 3%).

#### Locomotion probability (Fig. 4e-h)

A trial was classified as locomotion if any locomotion period fell within the 5-s stimulation window (0–5 s after trial start). For each session, the fraction of stimulated and of shuffle trials classified as locomotion was computed and compared with a two-sided Wilcoxon signed-rank test. Trials were also pooled across sessions and compared with Fisher’s exact test on the 2 × 2 table (condition × locomotion outcome).

#### Continuous locomotion probability (Fig. 4c,d, left)

Included stim trials were compared with shuffle trials generated for each session (see Shuffle trials above). For each session and condition, locomotion probability at each time point from −2 to 10 s around trial onset was defined as the fraction of trials in the locomotion state. The stimulated-minus-shuffle difference distributions were tested with a cluster-based permutation test (see closed-loop analysis above, 5000 permutations).

#### Shuffle test on locomotion probability within the stimulation window (Fig. 4c,d, right)

To determine whether the overall probability of locomotion following stimulation exceeded chance, shuffle onsets were redrawn 1,000 times. On each draw, every session received the same number of shuffle trials as the number of stimulated trials in the same session, sampled under the same locomotion constraints described above. For each random draw, the fraction of locomotion trials was computed, giving a null distribution of 1,000 values. The p value was the fraction of null values greater than the observed stimulated-trial probability.

#### Inter-bout interval (Fig. 4i-l)

Because open-loop stimulation was not triggered by movement, the start of the next trial does not mark the animal’s next initiation, so IBI was instead measured to the animal’s next movement onset. The IBI starting point was assigned per trial in one of three ways: 1. if the trial started in the first 0.5 sec of an ongoing locomotion bout, then the start was defined as the end of that bout; 2. if the animal was at rest at trial start and a locomotion bout began within the 5 s stimulation window, then the start was defined as the end of that bout; 3. and if the animal remained at rest throughout the stimulation window, then the start was defined as the stimulation start. The IBI was the time from this starting point to the next movement onset. Trials were excluded if no movement onset followed before the end of the session, or if another stimulation occurred between the starting point and the next movement onset. For sessions with at least three IBIs per condition, median IBIs of stimulated and shuffle trials were compared with a two-sided Wilcoxon signed-rank test. IBIs were also pooled across sessions and compared with a two-sided Wilcoxon rank-sum test.

### Evoked Dopamine Transient Quantification and Quartile Analysis (Supp. Fig. 4)

To test whether the behavioural effects of stimulation depended on the amount of evoked dopamine, we repeated the binary locomotion probability and median IBI analyses with stimulated trials grouped by the size of their evoked transient. Transient size was the integral of the dopamine signal (% ΔF/F) over the 5-s stimulation window (0–5 s after onset; baseline defined from SCH23390 experiments, **Fig. 1i-m**).

#### *Quartile analysis* (Supp. Fig. 4a-c, g-i)

Within each session, included stimulated trials were ranked by transient integral and split into four equal-sized groups (Q1, smallest, to Q4, largest), using each session’s own distribution. Sessions were included only if every quartile contained at least one trial (all sessions met this criteria). For each quartile, binary locomotion probability (locomotion within 0–1 s of onset) and median IBI were compared with the same session’s catch trials using two-sided Wilcoxon signed-rank tests across sessions, Bonferroni-corrected for the four quartile comparisons (significance at P < 0.05/4). The IBI analysis used the same inclusion criteria as the IBI analysis in **Fig. 3**.

#### Transients below the largest endogenous transient (Supp. Fig. 4e-f, k-l)

To exclude stimulations that produced more dopamine release than observed in each session, we identified the largest endogenous transient in each session. Periods from 1 s before to 7 s after every stimulation onset were excluded, and the 5-s window with the largest integral in the remaining dopamine trace was taken as that session’s largest endogenous transient. Only stimulated trials whose evoked integral was smaller than this value were included. Their binary locomotion probability and median IBI were compared with the same session’s catch trials using two-sided Wilcoxon signed-rank tests.

### Statistics and reproducibility

Some recordings, sessions and trials were excluded from analysis based on criteria that were fixed across both subpopulations and across stimulation and control groups. Full details are given in the relevant Methods subsections above. Exclusions fall into three categories: histology (two Calb1+ mice were excluded because of ChRmine expression spillover into the VTA), behavioral criteria (sessions were excluded from IBI analyses if the animal was running very little or running almost continuously, defined as a median catch-trial IBI outside 5 to 60 s, and open-loop trials were excluded if stimulation arrived during an already ongoing locomotion period) and analysis criteria (trials were excluded when no movement offset or no subsequent movement onset could be defined, and light pulses in the blue light control experiment were excluded when red and blue onsets fell within 0.2 s of one another).

For tests of statistical significance, all P values reported were calculated using non-parametric (not relying on assumptions that the data are drawn from any particular distribution) two-sided tests: paired Wilcoxon signed-rank tests for session-wise comparisons of stimulated against catch or shuffle trials, Wilcoxon rank-sum tests (also known as Mann–Whitney U-tests) for unpaired comparisons of pooled trials, Fisher’s exact tests for comparisons of proportions in pooled trials and Spearman’s rank correlation for monotonic trends over session time. The following shuffle tests were performed: a label-shuffle test on the area between empirical cumulative distribution functions, a cluster-based permutation test for time-resolved comparisons, a circular-shift test for correlations over session time and a redrawn-shuffle-trial test for open-loop locomotion probability. Each shuffled statistic is unsigned, so all the shuffle tests used are two-sided. In each case the P value was the proportion of resampled statistics at least as large as the observed statistic. The specific test used is stated in the main text and figure legends where P values are reported and in each methods subsection. Comparisons made across several bins of the same measure were corrected for multiple comparisons: Bonferroni correction across locomotion-duration bins and across evoked-transient quartiles, applied by dividing the significance threshold by the number of comparisons made, and the Benjamini–Hochberg procedure across bins of normalized session time, for which adjusted P values are reported. P values reported for Bonferroni-corrected comparisons are uncorrected and were evaluated against the corrected threshold, whereas P values reported for Benjamini–Hochberg-corrected comparisons are adjusted values. Effect sizes are reported as Cohen’s d. Stars (*) for reporting P values in figures were used in the following convention: ****P < 0.0001, ***P < 0.001, **P < 0.01, *P < 0.05 and P ≥ 0.05 (NS).

No statistical methods were used to pre-determine sample sizes, but our sample sizes are similar to those reported in previous publications. Within each session, trial type was randomized online by the closed-loop program, which drew a pseudorandom number at every detected movement onset and delivered stimulation with a fixed probability of 0.65, so that stimulated and catch trials were interleaved in an order unpredictable to the experimenter. Data collection and analysis were not performed blinded to the conditions of the experiments, as stimulation and control animals require different viral constructs, and as the two subpopulations project to different regions of striatum and therefore require recording from different locations. Exclusion criteria, however, were fixed in advance of the group comparisons, and all behavioral classification, trial selection and statistical testing were performed by automated scripts applied identically to all groups.

For reproducibility, the effect of stimulation on the transition from movement onset to locomotion was corroborated using several complementary analyses: a session-wise binary classification of locomotion trials, a time-resolved continuous measure of locomotion probability tested with cluster-based permutation, and the full grid of locomotion classification parameters (velocity threshold and sliding window length, Supp. Fig. 2). The effect on inter-bout intervals was corroborated using session median comparisons, pooled range-normalized distributions, cumulative distributions and a grid of session inclusion bounds (Supp. Fig. 5). The dependence of behavioral effects on the size of the evoked dopamine transient was assessed both across within-session quartiles and in the subset of trials evoking less dopamine than the largest endogenous transient of the same session (**Supp. Fig. 4**). The absence of ChRmine activation by the photometry excitation light was confirmed in separate control sessions (Supp. Fig. 1).

## Code Availability

Custom code used in this study will be available at GitHub (https://github.com/DombeckLab/He2026).

## Data Availability

The data, code, protocols, and key lab materials used and generated in this study are listed in a Key Resource Table (Supplementary Table 1) alongside their identifiers.

## Acknowledgements

We thank A. Miri, S. Xu, S. Nagappan and Y. Yu for comments on this project and manuscript, and M. Azcorra for help with figure design. This research was funded by Aligning Science Across Parkinson’s (ASAP-020600 and ASAP-025188) through the Michael J. Fox Foundation for Parkinson’s Research (MJFF). For the purpose of open access, the author has applied a CC BY public copyright license to all Author Accepted Manuscripts arising from this submission.

---

**Supplementary Figure 1:**
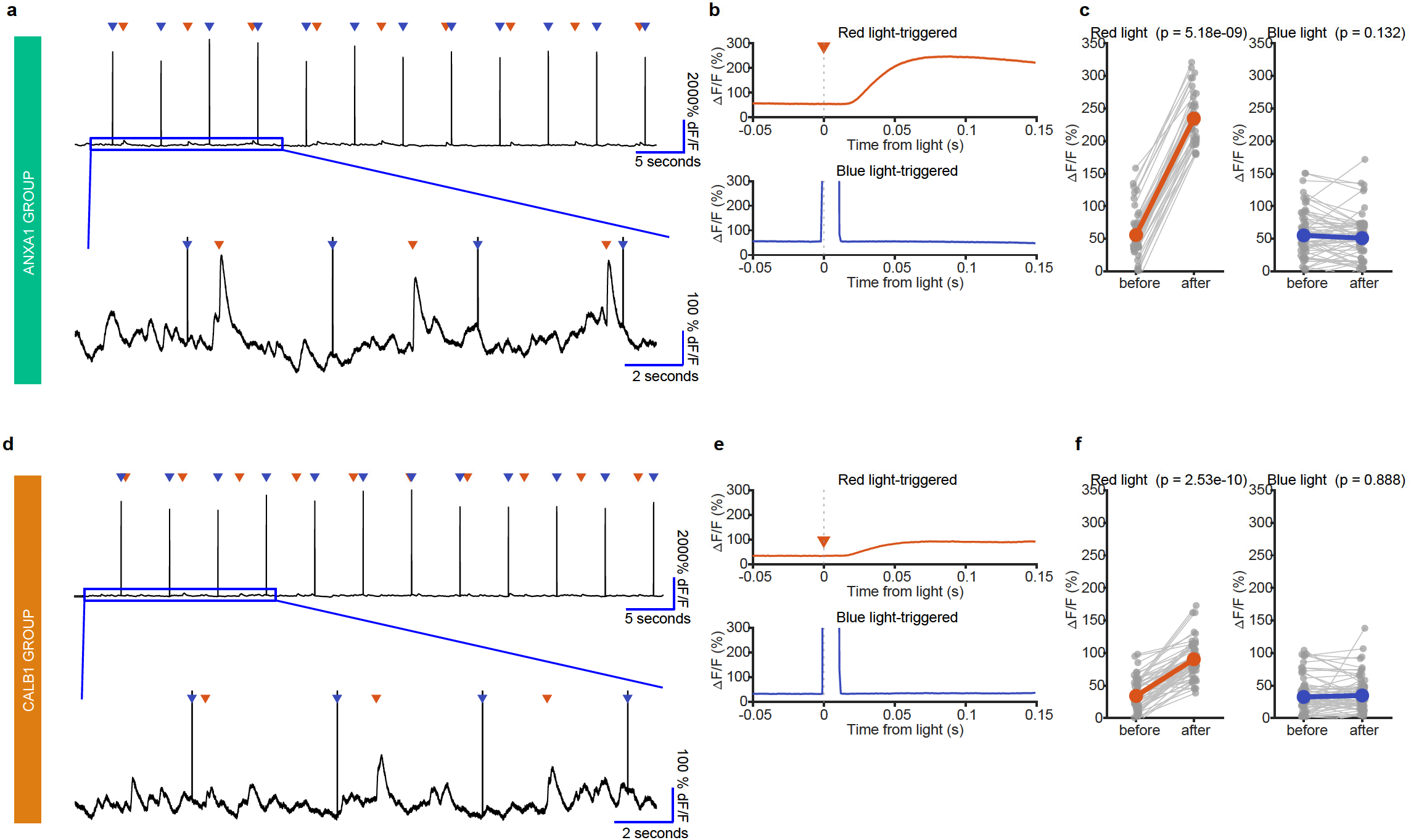
Blue excitation light in the striatum at the power level used for GRAB-DA3m fiber photometry does not evoke ChRmine-mediated dopamine release.a. Example recording from an Anxa1-stimulation mouse. (Details see Methods) For this control, continuous 470 nm GRAB-DA3m excitation light was reduced to 0.05 mW, and discrete 10ms pulse increases in power to 0.5 mW (also 470 nm) were applied, matching the 0.5mW excitation power used in all other photometry recordings. These blue light pulses were interleaved with 10ms pulses of 0.5 mW red light (635 nm). Blue and red triangles mark blue and red light delivery, respectively. Top, full trace; bottom, expanded view of the boxed region. **b.** GRAB-DA3m ΔF/F aligned to red light pulses (top) and blue light pulses (bottom), averaged across all pulses. Shading, mean ± s.e.m. Red light evokes a delayed, GRAB-DA3m transient over hundreds of milliseconds, as expected for GRAB-DA3m from rapid ChRmine stimulated dopamine release. In contrast, blue light pulses produce only an immediate step-like increase coincident with illumination, reflecting increased GRAB-DA3m excitation rather than evoked dopamine release, with no subsequent delayed response. If these blue light pulses activated ChRmine and drove dopamine release, they would have been followed by a GRAB-DA3m transient. **c.** Mean GRAB-DA3m ΔF/F before and after red light (left) and blue light (right) pulses. Before, −0.05 to −0.01 s relative to light onset; after, 0.11 to 0.15 s, chosen to fall after the illumination artifact and within the window of the red-light-evoked GRAB-DA3m response. Grey, individual trials; colored, mean. n = 45 red light and 57 blue light trials, two-sided Wilcoxon signed-rank test, p(red light) = 5.18e-9, p(blue light) = 0.132. **d–f.** Same as **a–c** but for the Calb1-stimulation group. n = 53 red light and 57 blue light trials, two-sided Wilcoxon signed-rank test, p(red light) = 2.53e-10, p(blue light) = 0.888.

**Supplementary Figure 2:**
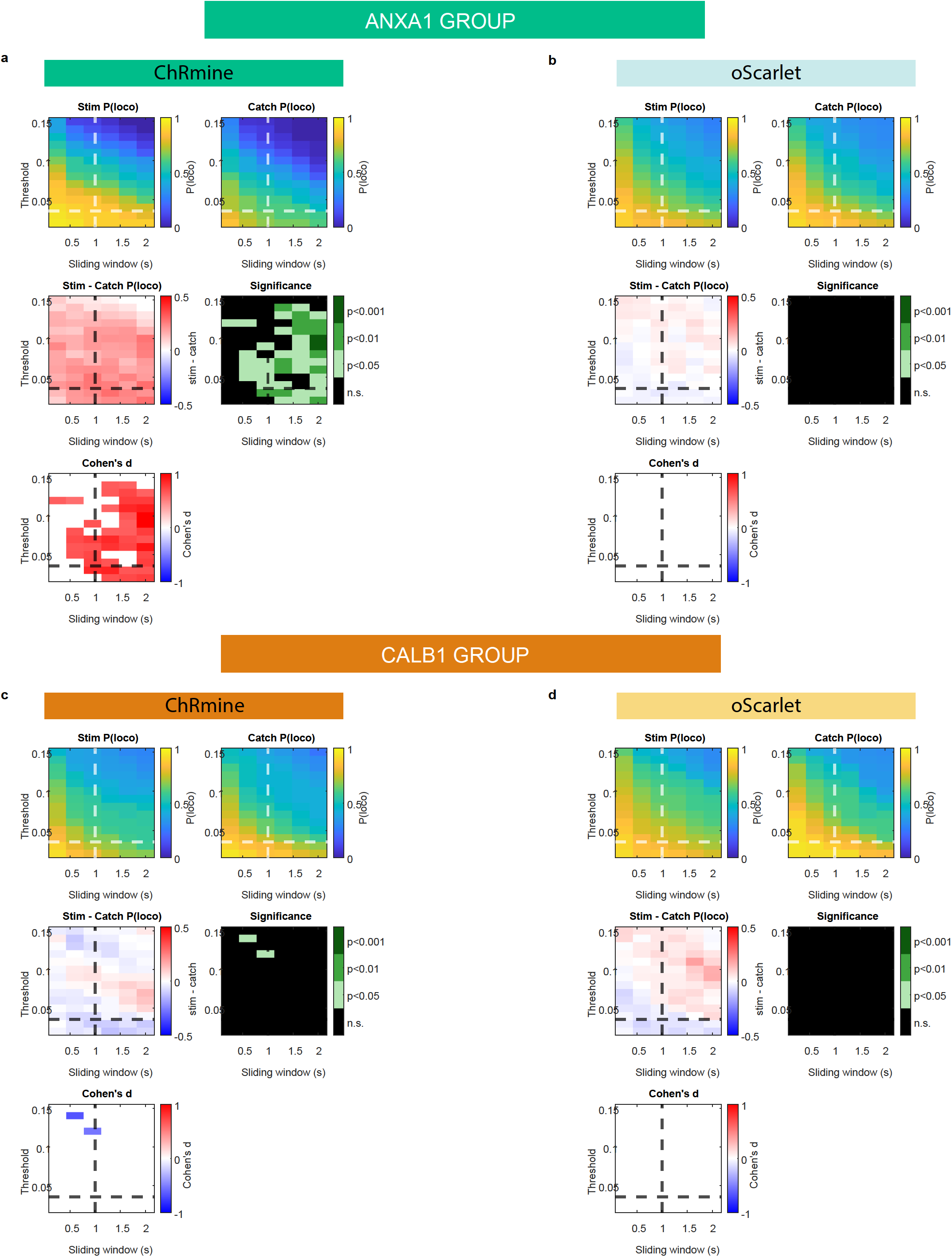
The Anxa1+ stimulation effect on locomotion probability is robust across locomotion classification criteria. Locomotion bouts were classified by two parameters: the velocity threshold for detecting a locomotion bout, and the duration of the sliding window searched for a bout following onset detection (Methods). All analyses were repeated across a grid of threshold values (0 to 0.15 m/s) and window durations (0.25 to 2 s). Dashed lines indicate the criteria used throughout the main text (threshold, 0.03 m/s; window, 1 s). **a.** Anxa1-stimulation group (ChRmine, n = 14 sessions from 7 mice). Top, probability that an onset transitions into a locomotion bout for stim (left) and catch (right) trials at each parameter combination. Middle left, difference in locomotion probability (stim minus catch). Middle right, significance of the stim versus catch comparison at each parameter combination, two-sided Wilcoxon signed-rank test at each parameter combination. Bottom, effect size (Cohen’s d); non-significant combinations are left white. **b.** Same as **a**, but for the Anxa1-control group (oScarlet, n = 21 sessions from 5 mice). **c.** Same as **a**, but for the Calb1-stimulation group (ChRmine, n = 16 sessions from 9 mice). **d.** Same as **a**, but for the Calb1-control group (oScarlet, n = 20 sessions from 5 mice).

**Supplementary Figure 3:**
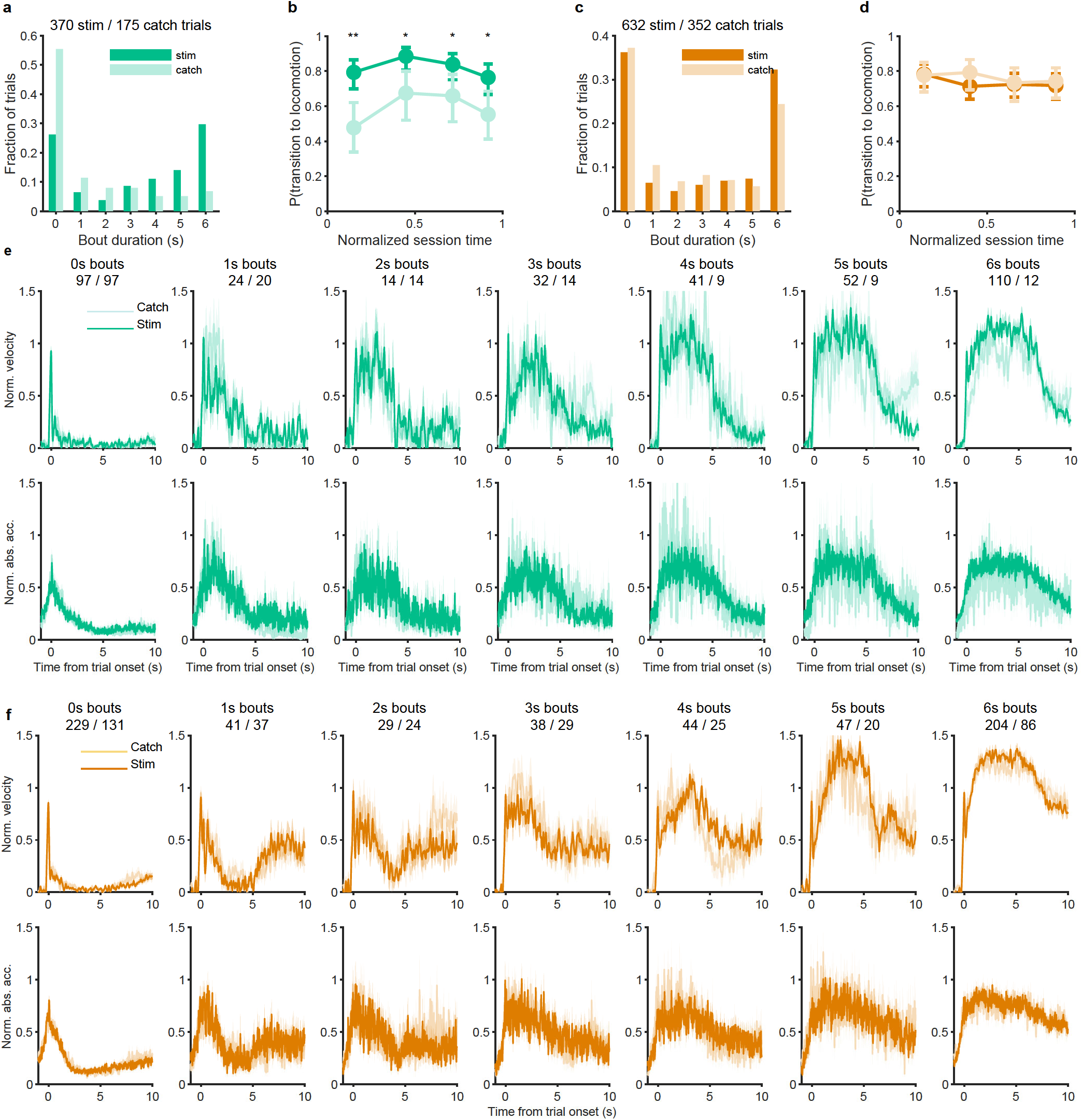
Anxa1+, but not Calb1+, stimulation increases distance travelled and bout duration without altering within-bout velocity or acceleration. **a.** Anxa1-stimulation and Anxa1-control groups (n = 7 mice, 14 sessions, 370 stim trials, 175 catch trials). Distributions of locomotion bout duration for stim and catch trials. Bouts are binned in 1 s increments; the 6 s bin contains all bouts of 6 s or longer. Numbers above the panel, stim/catch trials. **b.** Probability that a trial transitions into a locomotion bout across normalized session time, for stim and catch trials. Points, proportion of trials with a transition; error bars, Wilson score 95% confidence intervals. P = 0.0012 (Q1), 0.0120 (Q2), 0.0260 (Q3) and 0.0250 (Q4), two-sided Fisher’s exact test with Benjamini–Hochberg correction across quartiles. **c,d.** Same as **a,b**, but for the Calb1-stimulation and Calb1-control groups (n = 9 mice, 16 sessions, 632 stim trials, 352 catch trials.). **d.** P = 1.0000 (Q1), 1.0000 (Q2), 0.8726 (Q3) and 1.0000 (Q4), two-sided Fisher’s exact test with Benjamini–Hochberg correction across quartiles. **e.** Anxa1-stimulation group, trials grouped by locomotion bout duration (0 to 6 s). Top, normalized velocity aligned to trial onset; bottom, normalized absolute acceleration. Numbers above each column, stim/catch trials in that bin. Shaded regions denote mean ± s.e.m. **f.** Same as **e**, but for the Calb1-stimulation group.

**Supplementary Figure 4:**
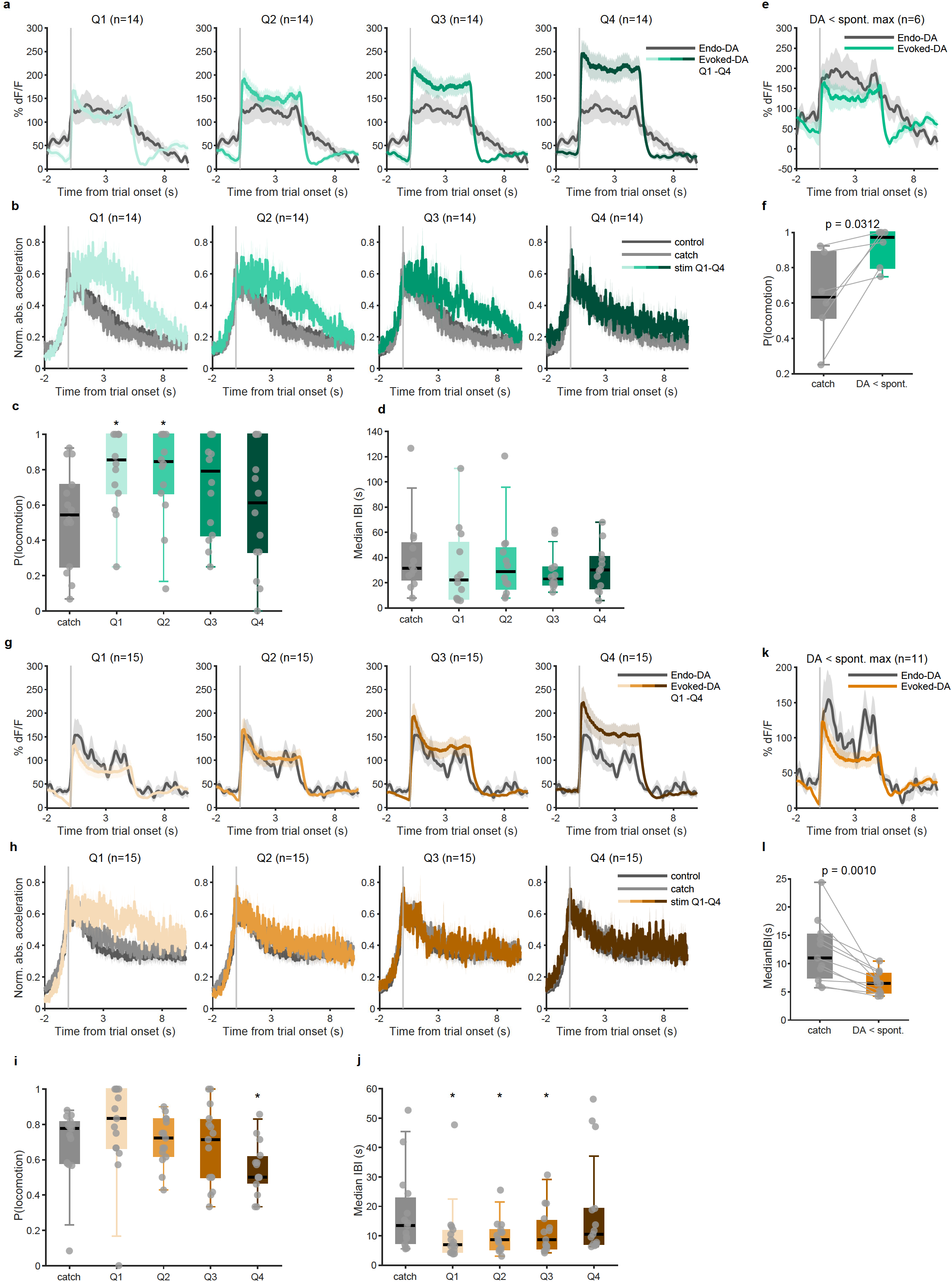
Optogenetic stimulation effects are strongest for the smallest evoked dopamine transients and persist even when only considering trials with evoked release below the largest endogenous transient. Stim trials were divided into quartiles (Q1 to Q4) by the integral of the evoked dopamine transient (defined within each session), from smallest (Q1) to largest (Q4). **a.** Anxa1-stimulation group. Mean evoked GRAB-DA3m ΔF/F aligned to stimulation onset for each quartile (teal) along with the mean GRAB-DA3m ΔF/F of the largest endogenous transient from each of the same sessions (large endogenous DA, grey). Vertical line, ChRmine stimulation onset. Shaded regions denote mean ± s.e.m. **b.** Normalized absolute acceleration for stim trials in each quartile from **a** (teal), catch trials (light grey) and Anxa1-control trials (dark grey). Vertical line, ChRmine stimulation onset. Shaded regions denote mean ± s.e.m. **c.** Probability that a trial transitions into a locomotion bout within 0 to 1 s of trial onset, for catch trials and each quartile (from **a**). Each quartile was compared with catch trials from the same sessions. Dots, individual sessions. P = 0.0063 (Q1), 0.0049 (Q2), 0.1514 (Q3) and 0.7197 (Q4), two-sided Wilcoxon signed-rank test with Bonferroni correction for four comparisons; asterisks denote P < 0.0125. Box plots show the median (centre line) and the interquartile range (IQR; box bounds, 25th–75th percentiles); whiskers extend to the minimum and maximum values, truncated at 1.5 × IQR from the box edges. **d.** Median IBI to the next movement onset for catch trials and each quartile (from **a**). P = 0.7646 (Q1), 1 (Q2), 0.7002 (Q3) and 0.6377 (Q4), two-sided Wilcoxon signed-rank test with Bonferroni correction for four comparisons. **e–f.** Anxa1-stimulation trials in which the evoked transient was smaller than the largest endogenous transient recorded in the same session. **e.** Mean evoked GRAB-DA3m ΔF/F for these trials (teal) and the largest endogenous transient (grey). **f.** Locomotion bout probability; P = 0.0312, two-sided Wilcoxon signed-rank test. **g–l.** Same as **a–f**, but for the Calb1-stimulation group. **i.** P = 0.4380 (Q1), 0.7562 (Q2), 0.5349 (Q3) and 0.0044 (Q4). **j.** P = 0.0084 (Q1), 0.0084 (Q2), 0.0020 (Q3) and 0.9780 (Q4). **l.** P = 0.0010. n values are given above each panel and refer to sessions.

**Supplementary Figure 5:**
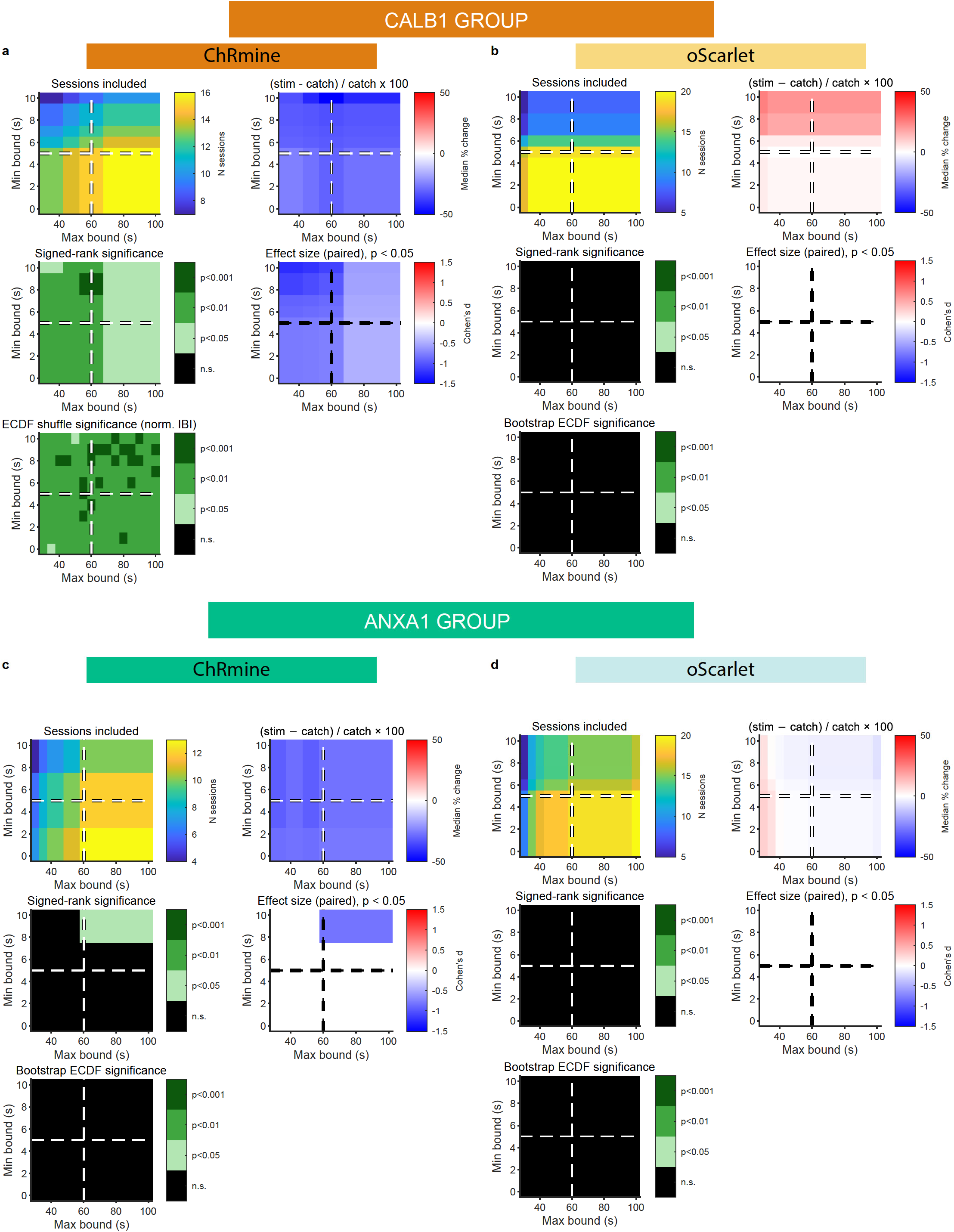
The Calb1+ stimulation effect on inter-bout interval (IBI) is robust across session inclusion criteria. Sessions were included only if their median catch IBI fell between a lower and an upper bound, and all analyses were repeated across a grid of bound values (minimum, 0 to 10 s; maximum, 30 to 100 s). Dashed lines indicate the criteria used throughout the main text (minimum, 5s; maximum, 60 s). **a.** Calb1-stimulation group (ChRmine). Top left, number of sessions included at each combination of bounds. Top right, median percentage change in IBI for stim relative to catch trials. Middle left, significance of the session-wise stim versus catch comparison, two-sided Wilcoxon signed-rank test. Middle right, effect size (Cohen’s d) for the same comparison. Bottom, significance of the trial-level stim versus catch comparison, shuffle test on the area between ECDFs with 10,000 shuffles. **b.** Same as **a**, but for the Calb1-control group (oScarlet). **c.** Same as **a**, but for the Anxa1-stimulation group (ChRmine). **d.** Same as **a**, but for the Anxa1-control group (oScarlet).

**Supplementary Figure 6:**
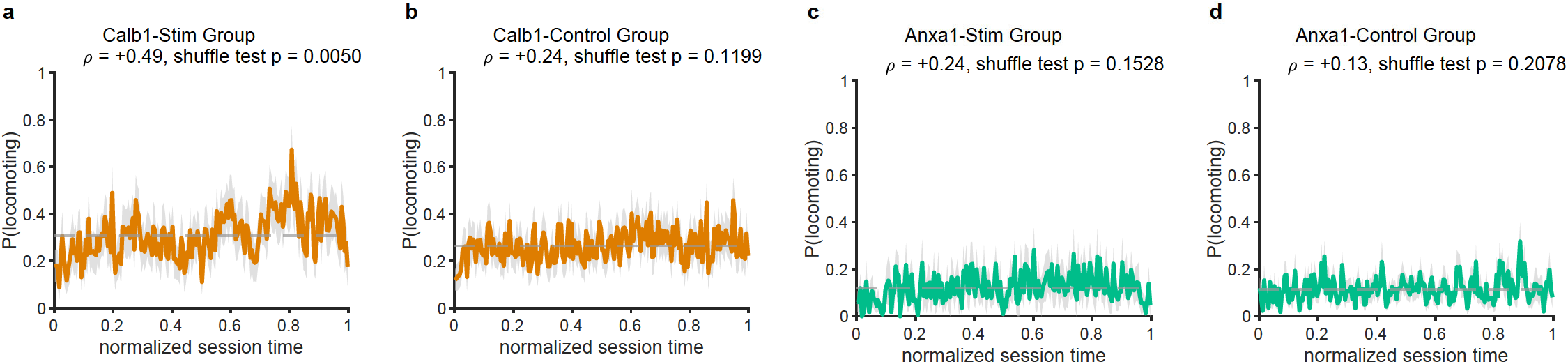
Calb1+ stimulation group shows increased locomotion probability over sessions. Same exclusion criteria applied as in Figure 3 (see Methods) **a.** Probability of locomotion across normalized session time: the fraction of sessions with a locomotion bout at each time point. Shaded regions, mean ± s.e.m. across sessions. (ρ = 0.49, p = 0.005, Spearman’s ranked correlation with shuffle test, 1000 shuffles, n = 15 sessions.) **b-d.** Same as **a**, but for Calb1-control, Anxa1-stim, and Anxa1-control groups. **b.** Calb1-control group ρ = 0.24, p = 0.1199 from n = 19 sessions; **c.** Anxa1-stim group, ρ = 0.24, p = 0.1528 from n = 12 sessions; **d.** Anxa1-control group, ρ = 0.13, p = 0.2078 from n = 19 sessions

**Supplementary Figure 7:**
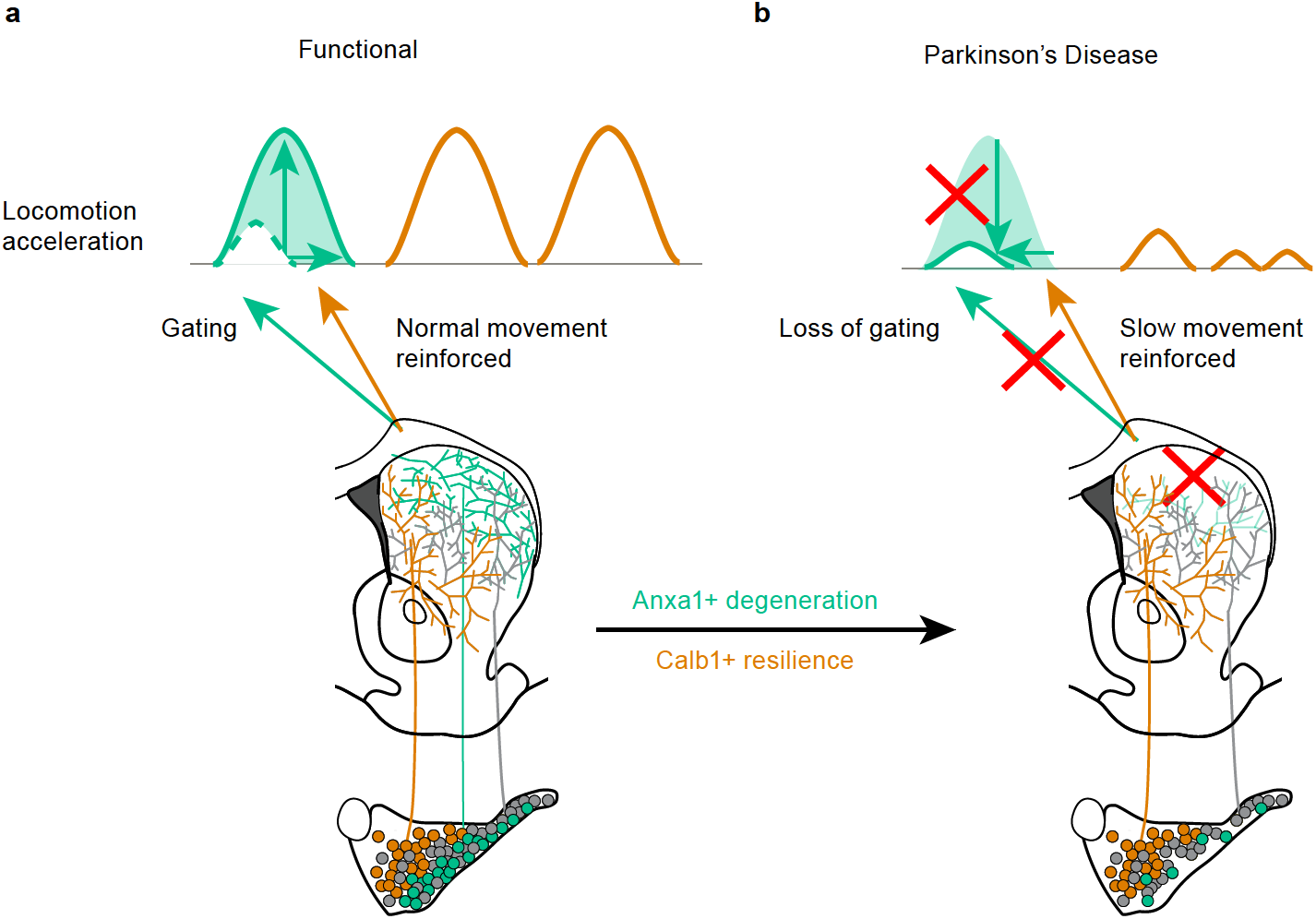
Proposed model of subtype-specific dopaminergic modulation of locomotion and its disruption in Parkinson’s disease. **a.** Functional state. Anxa1+ neurons (teal) project to DLS and gate the transition from movement onset into locomotion, increasing the probability of a locomotion bout reflected in acceleration and duration (teal arrow; dashed curve, no-locomotion onset). Calb1+ neurons (orange) project to MS and reinforce the executed movement, shortening the interval to the next bout (orange curves). Together, gating and reinforcement sustain movements of normal vigor at regular intervals. **b.** Parkinson’s disease. Selective degeneration of Anxa1+ neurons removes the gating signal, so onsets transition into locomotion bouts less often, reflected in reduced acceleration and duration (red crosses) and instead the onset transitions back to a resting state. Calb1+ neurons are relatively resilient and continue to reinforce the movements that do occur, now slowed or jerky, producing progressively smaller movements and less frequent locomotion bouts.

## References

1. Howe, M. W. & Dombeck, D. A. Rapid signalling in distinct dopaminergic axons during locomotion and reward. Nature 535, 505–510 (2016).

2. Da Silva, J. A., Tecuapetla, F., Paixão, V. & Costa, R. M. Dopamine neuron activity before action initiation gates and invigorates future movements. Nature 554, 244–248 (2018).

3. Markowitz, J. E. et al. Spontaneous behaviour is structured by reinforcement without explicit reward. Nature 10.1038/s41586-022-05611-2 (2023) doi:10.1038/s41586-022-05611-2.

4. Tang, J. C. Y. et al. Dynamic behaviour restructuring mediates dopamine-dependent credit assignment. Nature 626, 583–592 (2024).

5. Coddington, L. T. & Dudman, J. T. The timing of action determines reward prediction signals in identified midbrain dopamine neurons. Nature Neuroscience 21, 1563–1573 (2018).

6. Saunders, B. T., Richard, J. M., Margolis, E. B. & Janak, P. H. Dopamine neurons create Pavlovian conditioned stimuli with circuit-defined motivational properties. Nature Neuroscience 21, 1072–1083 (2018).

7. Howard, C. D., Li, H., Geddes, C. E. & Jin, X. Dynamic Nigrostriatal Dopamine Biases Action Selection. Neuron 93, 1436–1450.e8 (2017).

8. Bova, A. et al. Precisely timed dopamine signals establish distinct kinematic representations of skilled movements. eLife 9, e61591 (2020).

9. Liu, H. et al. Subsecond dopamine fluctuations do not specify the vigor of ongoing actions. Nat Neurosci 1–7 (2025) doi:10.1038/s41593-025-02102-1.

10. Hamilos, A. E. et al. Dopamine reward transients calibrate movement timing via next-trial updates. Nature 1–11 (2026) doi:10.1038/s41586-026-11286-w.

11. Hamilos, A. E. et al. Slowly evolving dopaminergic activity modulates the moment-to-moment probability of reward-related self-timed movements. Elife 10, e62583 (2021).

12. Bakhurin, K. et al. Dopamine dynamics during stimulus-reward learning in mice can be explained by performance rather than learning. Nat Commun 16, 9081 (2025).

13. Kim, K. M. et al. Optogenetic Mimicry of the Transient Activation of Dopamine Neurons by Natural Reward Is Sufficient for Operant Reinforcement. PLOS ONE 7, e33612 (2012).

14. Coddington, L. T. & Dudman, J. T. Learning from Action: Reconsidering Movement Signaling in Midbrain Dopamine Neuron Activity. Neuron 104, 63–77 (2019).

15. Poulin, J. F. et al. Mapping projections of molecularly defined dopamine neuron subtypes using intersectional genetic approaches. Nature Neuroscience 21, 1260–1271 (2018).

16. Azcorra, M. et al. Unique functional responses differentially map onto genetic subtypes of dopamine neurons. Nat Neurosci 1–13 (2023) doi:10.1038/s41593-023-01401-9.

17. Fushiki, A. et al. A Vulnerable Subtype of Dopaminergic Neurons Drives Early Motor Deficits in Parkinson’s Disease. 2024.12.20.629776 Preprint at 10.1101/2024.12.20.629776 (2026).

18. Mantas, I. et al. Anxa1+ dopamine neuron vulnerability defines prodromal Parkinson’s disease bradykinesia and procedural motor learning impairment. 2024.12.22.629963 Preprint at 10.1101/2024.12.22.629963 (2024).

19. Montague, P. R., Dayan, P. & Sejnowski, T. J. A framework for mesencephalic dopamine systems based on predictive Hebbian learning. J Neurosci 16, 1936–1947 (1996).

20. Schultz, W., Dayan, P. & Montague, P. R. A Neural Substrate of Prediction and Reward. Science 275, 1593–1599 (1997).

21. Wise, R. A. Dopamine, learning and motivation. Nat Rev Neurosci 5, 483–494 (2004).

22. Schultz, W. Predictive Reward Signal of Dopamine Neurons. Journal of Neurophysiology 80, 1– 27 (1998).

23. Adamantidis, A. R. et al. Optogenetic Interrogation of Dopaminergic Modulation of the Multiple Phases of Reward-Seeking Behavior. J. Neurosci. 31, 10829–10835 (2011).

24. Olds, J. & Milner, P. Positive reinforcement produced by electrical stimulation of septal area and other regions of rat brain. Journal of Comparative and Physiological Psychology 47, 419–427 (1954).

25. Hoebel, B. G. et al. Self-injection of amphetamine directly into the brain. Psychopharmacology 81, 158–163 (1983).

26. Steinberg, E. E. et al. A causal link between prediction errors, dopamine neurons and learning. Nat Neurosci 16, 966–973 (2013).

27. Hamid, A. A. et al. Mesolimbic dopamine signals the value of work. Nat Neurosci 19, 117–126 (2016).

28. Mohebi, A., Wei, W., Pelattini, L., Kim, K. & Berke, J. D. Dopamine transients follow a striatal gradient of reward time horizons. Nat Neurosci 27, 737–746 (2024).

29. Berke, J. D. What does dopamine mean? Nat Neurosci 21, 787–793 (2018).

30. Gershman, S. J. et al. Explaining dopamine through prediction errors and beyond. Nat Neurosci 27, 1645–1655 (2024).

31. Lahiri, A. K. & Bevan, M. D. Dopaminergic Transmission Rapidly and Persistently Enhances Excitability of D1 Receptor-Expressing Striatal Projection Neurons. Neuron 106, 277–290.e6 (2020).

32. Cai, X. et al. Dopamine dynamics are dispensable for movement but promote reward responses. Nature 1–9 (2024) doi:10.1038/s41586-024-08038-z.

33. Liu, G. et al. Aldehyde dehydrogenase 1 defines and protects a nigrostriatal dopaminergic neuron subpopulation. J Clin Invest 124, 3032–3046 (2014).

34. Sgobio, C. et al. Aldehyde dehydrogenase 1–positive nigrostriatal dopaminergic fibers exhibit distinct projection pattern and dopamine release dynamics at mouse dorsal striatum. Sci Rep 7, 5283 (2017).

35. Poulin, J. F., Gaertner, Z., Moreno-Ramos, O. A. & Awatramani, R. Classification of Midbrain Dopamine Neurons Using Single-Cell Gene Expression Profiling Approaches. Trends in Neurosciences 43, 155–169 (2020).

36. Pereira Luppi, M., et al. Sox6 expression distinguishes dorsally and ventrally biased dopamine neurons in the substantia nigra with distinctive properties and embryonic origins. Cell Reports 37, 109975 (2021).

37. Moreno-Ramos, O. A. et al. Coordinated spatial organization of basal ganglia structures revealed by dopamine subtype projectome mapping. 2026.10.21.760539 Preprint at 10.64898/2026.10.21.760539 (2026).

38. Wu, J. et al. Distinct Connectivity and Functionality of Aldehyde Dehydrogenase 1a1-Positive Nigrostriatal Dopaminergic Neurons in Motor Learning. Cell Reports 28, 1167–1181.e7 (2019).

39. Hadjas, L. C. et al. Parkinson’s Disease-vulnerable and -resilient dopamine neurons display opposite responses to excitatory input. 2025.06.03.657460 Preprint at 10.1101/2025.06.03.657460 (2025).

40. Bolduc, C. et al. Calbindin stratifies midbrain dopaminergic neurons governing distinct aspects of locomotion. Proceedings of the National Academy of Sciences 123, e2613593123 (2026).

41. Habib, A., et al. Subtype-specific roles of nigrostriatal dopaminergic neurons in motor and associative learning. and 5, N/A-N/A (2025).

42. Dong, J. et al. Molecularly distinct striatonigral neuron subtypes differentially regulate locomotion. Nat Commun 16, 2710 (2025).

43. Gaertner, Z. et al. Molecular and spatial transcriptomic classification of midbrain dopamine neurons and their alterations in a LRRK2G2019S model of Parkinson’s disease. eLife 13, RP101035 (2025).

44. Fenno, L. E. et al. Comprehensive Dual- and Triple-Feature Intersectional Single-Vector Delivery of Diverse Functional Payloads to Cells of Behaving Mammals. Neuron 107, 836–853.e11 (2020).

45. Zhuo, Y. et al. Improved green and red GRAB sensors for monitoring dopaminergic activity in vivo. Nat Methods 21, 680–691 (2024).

46. Fiorillo, C. D., Tobler, P. N. & Schultz, W. Discrete Coding of Reward Probability and Uncertainty by Dopamine Neurons. Science 299, 1898–1902 (2003).

47. Poulin, J.-F. et al. Defining midbrain dopaminergic neuron diversity by single-cell gene expression profiling. Cell Rep 9, 930–943 (2014).

48. La Manno, G. et al. Molecular Diversity of Midbrain Development in Mouse, Human, and Stem Cells. Cell 167, 566–580.e19 (2016).

49. Saunders, A. et al. Molecular Diversity and Specializations among the Cells of the Adult Mouse Brain. Cell 174, 1015–1030.e16 (2018).

50. Yaghmaeian Salmani, B., et al. Transcriptomic atlas of midbrain dopamine neurons uncovers differential vulnerability in a Parkinsonism lesion model. eLife 12, RP89482 (2024).

51. Kamath, T. et al. Single-cell genomic profiling of human dopamine neurons identifies a population that selectively degenerates in Parkinson’s disease. Nat Neurosci 25, 588–595 (2022).

52. Lerner, T. N. et al. Intact-Brain Analyses Reveal Distinct Information Carried by SNc Dopamine Subcircuits. Cell 162, 635–647 (2015).

53. Menegas, W., Akiti, K., Amo, R., Uchida, N. & Watabe-Uchida, M. Dopamine neurons projecting to the posterior striatum reinforce avoidance of threatening stimuli. Nat Neurosci 21, 1421– 1430 (2018).

54. Parker, N. F. et al. Reward and choice encoding in terminals of midbrain dopamine neurons depends on striatal target. Nat Neurosci 19, 845–854 (2016).

55. Crittenden, J. R. et al. Striosome–dendron bouquets highlight a unique striatonigral circuit targeting dopamine-containing neurons. Proceedings of the National Academy of Sciences 113, 11318– 11323 (2016).

56. Evans, R. C., et al. Functional Dissection of Basal Ganglia Inhibitory Inputs onto Substantia Nigra Dopaminergic Neurons. Cell Reports 32, (2020).

57. Watabe-Uchida, M., Zhu, L., Ogawa, S. K., Vamanrao, A. & Uchida, N. Whole-Brain Mapping of Direct Inputs to Midbrain Dopamine Neurons. Neuron 74, 858–873 (2012).

58. Lazaridis, I. et al. Striosomes control dopamine via dual pathways paralleling canonical basal ganglia circuits. Current Biology 34, 5263–5283.e8 (2024).

59. Jong, J. W. de et al. A Neural Circuit Mechanism for Encoding Aversive Stimuli in the Mesolimbic Dopamine System. Neuron 101, 133–151.e7 (2019).

60. Lammel, S., Lim, B. K. & Malenka, R. C. Reward and aversion in a heterogeneous midbrain dopamine system. Neuropharmacology 76, 351–359 (2014).

61. Masset, P. et al. Multi-timescale reinforcement learning in the brain. Nature 642, 682–690 (2025).

62. Cai, L. X. et al. Distinct signals in medial and lateral VTA dopamine neurons modulate fear extinction at different times. eLife 9, e54936 (2020).

63. Mohebi, A. et al. Dissociable dopamine dynamics for learning and motivation. Nature 570, 65– 70 (2019).

64. Lodder, B. et al. Tonic dopamine regulates cell-type-specific PKA activity and motivated behavior. 2026.11.18.767692 Preprint at 10.64898/2026.11.18.767692 (2026).

65. Lee, R. S., Mattar, M. G., Parker, N. F., Witten, I. B. & Daw, N. D. Reward prediction error does not explain movement selectivity in DMS-projecting dopamine neurons. eLife 8, e42992 (2019).

66. Tsai, H.-C. et al. Phasic Firing in Dopaminergic Neurons Is Sufficient for Behavioral Conditioning. Science 324, 1080–1084 (2009).

67. Coddington, L. T., Lindo, S. E. & Dudman, J. T. Mesolimbic dopamine adapts the rate of learning from action. Nature 614, 294–302 (2023).

68. Barter, J. W. et al. Beyond reward prediction errors: the role of dopamine in movement kinematics. Front. Integr. Neurosci. 9, (2015).

69. Tsutsui-Kimura, I. et al. Dopamine in the tail of the striatum facilitates avoidance in threat– reward conflicts. Nat Neurosci 28, 795–810 (2025).

70. Jørgensen, S. H. et al. Behavioral encoding across timescales by region-specific dopamine dynamics. Proceedings of the National Academy of Sciences 120, e2215230120 (2023).

71. McCaffery, P. & Dräger, U. C. High levels of a retinoic acid-generating dehydrogenase in the meso-telencephalic dopamine system. Proceedings of the National Academy of Sciences 91, 7772–7776 (1994).

72. del Rey, N. L.-G. et al. Calbindin and Girk2/Aldh1a1 define resilient vs vulnerable dopaminergic neurons in a primate Parkinson’s disease model. NPJ Parkinsons Dis 10, 165 (2024).

73. Ito, H., Goto, S., Sakamoto, S. & Hirano, A. Calbindin-D28k in the basal ganglia of patients with parkinsonism. Ann Neurol 32, 543–550 (1992).

74. Carmichael, K. et al. Function and Regulation of ALDH1A1-Positive Nigrostriatal Dopaminergic Neurons in Motor Control and Parkinson’s Disease. Front Neural Circuits 15, 644776 (2021).

75. Evans, R. C., Zhu, M. & Khaliq, Z. M. Dopamine Inhibition Differentially Controls Excitability of Substantia Nigra Dopamine Neuron Subpopulations through T-Type Calcium Channels. J. Neurosci. 37, 3704–3720 (2017).

76. Chen, C. et al. Leucine-rich repeat kinase 2 impairs the release sites of Parkinson’s disease vulnerable dopamine axons. Nat Commun 10.1038/s41467-026-75194-3 (2026) doi:10.1038/s41467-026-75194-3.

77. Schonfeld, E. et al. Identification of a human Anxa1-associated dopaminergic population linked to Parkinson’s disease vulnerability and sensorimotor putaminal networks. 2026.11.20.766782 Preprint at 10.64898/2026.11.20.766782 (2026).

78. Kang, S. Y. et al. Characteristics of the Sequence Effect in Parkinson’s Disease. Mov Disord 25, 2148–2155 (2010).

79. McGregor, M. M. et al. Distinct forms of dopamine transmission control locomotion and learning. 2026.07.24.740623 Preprint at 10.64898/2026.07.24.740623 (2026).

80. Bourne, J. A. SCH 23390: The First Selective Dopamine D1-Like Receptor Antagonist. CNS Drug Rev 7, 399–414 (2001).

81. Maris, E. & Oostenveld, R. Nonparametric statistical testing of EEG- and MEG-data. J Neurosci Methods 164, 177–190 (2007).

